# Fiber-Based Endoscopes for Non-Surgical Interrogation of Enteric Neurophysiology

**DOI:** 10.64898/2026.12.27.776673

**Authors:** Taylor M. Cannon, Gari L. Eberly, Ethan J. Frey, Keisuke Nagao, Emmanuel Vargas Paniagua, Nasim Biglari, Scott Machen, Julia Sit, Alexander Weiden, Zuri A. Sullivan, Polina Anikeeva

## Abstract

Optical imaging of neural activity revolutionized the study of brain circuits. However, no comparable technologies exist to longitudinally probe enteric nervous system dynamics, limiting our understanding of gastrointestinal physiology. Here we present Fiberscope, a flexible fiber-based endoscopic system for non-invasive procedure-based fluorescence imaging and local chemical interrogation of colon physiology. Fiberscope’s polymer optical fiber bundle relays spatially resolved internal fluorescence images to external optics. Two-color imaging allows for simultaneous acquisition of neuronal and vascular signals. A motion detection algorithm enables quantification of local colon motility. We deploy Fiberscopes to monitor enteric neuron activity, vascular permeability, and colonic motility during colitis from onset and through recovery (>3 weeks). We find that changes in colonic physiology persist even after weight recovery, suggesting a possible mechanism for long-term gastrointestinal distress following acute inflammation. The Fiberscope unlocks longitudinal study of enteric neural circuits and gut physiology, empowering future diagnostics and treatments of gastrointestinal conditions.

## Introduction

The enteric nervous system (ENS) controls gastrointestinal (GI) function^1^. It coordinates gastrointestinal motility patterns^2^, secretions^3^, and blood flow^4^ to support nutrient absorption and immunological responses. Although ENS dysregulation has been linked to common GI conditions such as inflammatory bowel disease^5^ and irritable bowel syndrome^6^, it remains unknown how pathological neural activity patterns emerge over time and contribute to disease, motivating further study of ENS dynamics and its regulation of GI physiology.

Recording ENS activity *in vivo* necessitates navigating the mobile GI tract without perforating its delicate tissue and collecting signals attenuated by turbid luminal contents along several centimeters of gut wall^7^. Studies of mammalian ENS dynamics commonly rely on *ex vivo* tissue preparations that do not support chronic monitoring^8^. Alternatively, implanted intravital windows expose a specific GI tract region for optical imaging^9^. However, surgical installation may yield foreign-body response and biofouling manifesting in reduced signal quality. Non-invasive approaches reliant on temporary tissue transparency have revolutionized anatomical imaging, but their reliance on dye solutions have so far impeded functional imaging in the visible range^10^. Consequently, there remains a need to develop technologies capable of recording ENS activity and its effects on local GI physiology over disease progression timescales (weeks to months).

Here, we demonstrate a fiber-based endoscopic imaging system, Fiberscope, that enables non-surgical, daily fluorescence-based visualization of multiple physiological signals in the colon of lightly anesthetized mice (Fig. 1a). The Fiberscope couples a thermally drawn multicore polymer fiber to a microfluidic channel for concomitant imaging and chemical modulation. Optical isolation between adjacent microscale cores enables spatially resolved relay of fluorescent patterns from the colon wall to a camera. A two-color microscope allows for the recording of two physiological characteristics simultaneously. The endoscope is inserted rectally and can be rotated (360°) and translated within the colon (up to 2 cm translation) to capture centimeter-scale fields of view. To extract interpretable physiological signals from the moving background during peristalsis we develop motion detection algorithms that quantify local colonic contractility.

**Fig 1:**
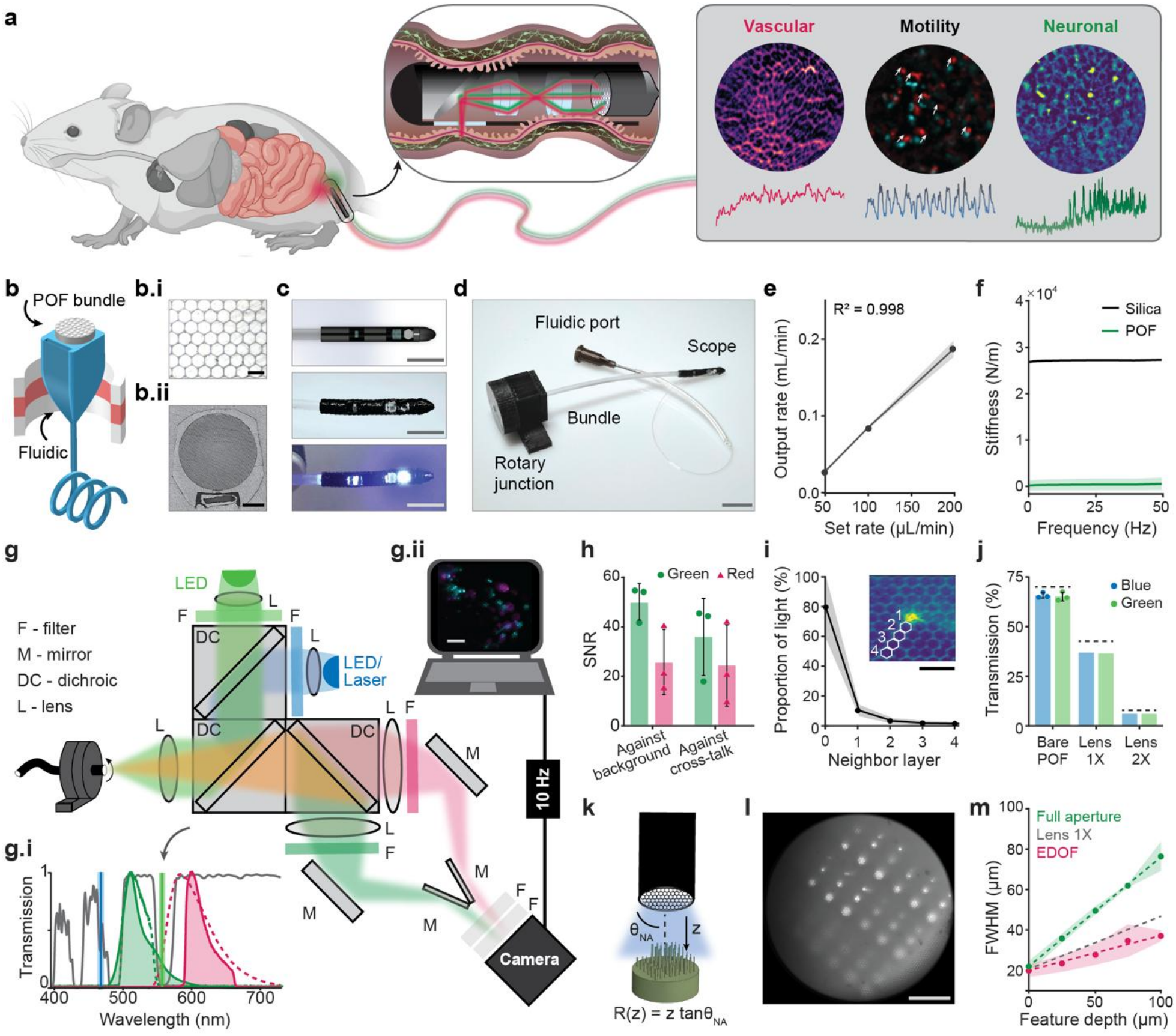
Fiberscope – a fiber-based endoscopy platform for colon imaging in mice. **a,** Application of the Fiberscope *in vivo* to record vascular, motility, and neuronal signals. **b,** Thermal drawing diagram for integration of a polymer optical fiber (POF) bundle into a microscale housing equipped with a fluidic channel. Micrographs of the POF structure (**b.i,** scale bar, 20 µm) and the combined opto-fluidic interface (**b.ii,** scale bar 100 µm). **c,** Diagram and photos of the POF bundle assembled into a lensed endoscope. Scale bar, 5 mm. **d,** Integration of the lensed endoscope with a rotary junction and a fluidic port. Scale bar, 1 cm. **e,** Validation of microfluidic channel output over input port flow rates between 50-200 µL/min (*n* = 3). Line, mean; shaded region, standard deviation (s.d.). **f,** Bending stiffness of a 2 mm POF and a commercial silica fiber (*n* = 3). Line, mean; shaded region, s.d. **g,** Back-end epifluorescence microscope for imaging signals collected by the Fiberscope, including (**g.i**) a multi-band dichroic mirror to simultaneously capture (**g.ii**) green-(λ ∈ 525 – 550 nm) and red-(wavelength, λ ∈ 593 – 668 nm) channel data. **h,** Signal-to-noise ratio (SNR) of green and red fluorescence channels against background noise and inter-channel crosstalk (*n* = 3). Bars, mean; error bars, s.d. **i,** Crosstalk between a central bundle core and neighbor layers of increasing radii (*n* = 26 ROIs from 1 fiber bundle). Line, mean; shaded region, s.d. Scale bar, 50 µm. **j,** Assessment of optical transmission efficiency of the bare, angle-cleaved POF bundle against lensed assemblies with 1X or 2X magnification and theoretical calculations (dotted line) for blue (470 nm) and green (565 nm) LED excitation sources. (*n* = 3,1,1 for bare POF, Lens 1X, Lens 2X, respectively). Bars, mean; error bars, s.d. **k,** Imaging a 3D resolution target for single-shot depth-of-focus (DOF) quantification. **l,** Representative image of the target captured by a POF fiber bundle. Scale bar, 100 µm. **m,** DOF calculation for resolution target data reconstructed using all pixels within each bundle core versus that of the same data reconstructed using the extended depth-of-focus (eDOF) method or the lensed endoscope (*n* = 3 features per depth). Markers, mean; shaded region, s.d.; dotted line, line of best fit.

Together, this platform supports rich characterization of enteric neuron activity, vascular dynamics, and gut motility over indefinite experimental timelines, facilitating previously intractable monitoring of colon physiology and pathology. We characterize Fiberscope imaging performance and then apply this platform to track changes in vascularization, colonic motility, and ENS dynamics in a model of colitis from onset through a 2-week recovery period. We find that functional alterations persist even after the recovery of the animal weight and local tissue, providing evidence that ENS function can remain altered after transient inflammation.

### Fiberscope fabrication and characterization

The Fiberscope was fabricated by inserting a polymer optical fiber (POF) bundle (13,000 hexagonally close-packed cores, 16 µm core diameter) into a thermally drawn jacket integrating a peelable microfluidic channel^11^ for facile connection to a syringe pump (**Fig. 1b**, Fig. S1). The insertion end of the Fiberscope with a diameter of 2 mm (3.14 mm^2^ field of view (FOV), 17 µm inter-core pitch feature discrimination) can be prepared by cutting and polishing the POF bundle at a 45° angle (Fig. 1b.i-b.ii, Fig. S2) or by inserting it into a 3D-printed housing equipped with microlenses and a 45° rod mirror (**Fig. 1c**, Fig. S3).

The completed assembly is coupled to a rotary junction for 360° visualization and a microfluidic port (**Fig. 1d**) for controlled delivery of modulatory compounds (**Fig. 1e**). Due to the polymer core (PMMA) and cladding (fluoropolymer) of the POF bundle, its bending stiffness is ∼13 times lower than that of an equivalently sized (2 mm diameter) silica fiber over physiologically relevant frequencies (0.5 – 50 Hz, **Fig. 1f**, Fig. S4). Repeated insertion of the Fiberscope into the colon over 5 imaging sessions did not cause tissue injury, indicating that the device is flexible enough to non-perturbatively navigate the distal colon (Fig. S5).

The multicore fiber is coupled to a custom epifluorescence microscope setup permitting simultaneous image collection at 10 Hz in green (525 – 550 nm) and red (593 – 668 nm) channels (**Fig. 1g**, Fig. S6), with emission bands split by a multiband dichroic mirror (**Fig. 1gi**) prior to their registration and recombination in post-processing, as shown for an ensemble of green and red fluorescent microspheres (**Fig. 1gii**). The cascaded emission filter design allows for high signal-to-noise ratios (SNR) for the green and red channels as compared to background areas lacking either fluorescence signal (green: 50, red: 26), as well as low spectral crosstalk between co-registered areas with only green or red fluorescence (green: 36, red: 24) (**Fig. 1h**). The 10 Hz sampling rate was selected to capture the activity of enteric neurons (spontaneous firing rate = 0.5 – 5 Hz)^12^.

The POF bundle exhibits low inter-core crosstalk and preserves spatially coherent image transmission along its length (80 ± 22 % of light restricted to central core, **Fig. 1i**), comparable to silica fiber bundle performance^13^. Although the angle-cleaved fiber endoscope without the lensed extension lacks an intrinsic focusing mechanism, its low longitudinal loss (<0.35 dB/m at 650 nm^14^) and high numerical aperture (NA = 0.5) manifest in high optical transmission (∼65%), whereas NA mismatch between the fiber and commercially available microlenses producing 1X (NA = 0.25) or 2X (NA = 0.11) magnification reduce transmission efficacy to ∼40% or ∼11%, respectively (**Fig. 1j**). To investigate the impact of image defocusing on signal-to-noise ratio (SNR), we designed a fluorescent calibration target with features mimicking sizes (8 – 48 µm) and depths (0 – 125 µm) of enteric ganglia structures (**Fig. 1k-l**). We imaged the target with lensed and unlensed devices and found that with additional post-processing based on an extended depth of focus (eDOF) approach^15^, similar performance can be achieved in preservation of feature sizes with increasing target depth for both devices, even in the presence of ambient fluorescence background (**Fig. 1m**, Fig. S7). To adjust device FOV and resolution without a lensed array, we thermally drew custom polymer fiber bundles with diameters (500 – 1000 µm) and core sizes (15 – 30 µm) suitable for *in vivo* imaging (Fig. S8). However, these fiber bundles exhibited higher optical losses, so the angle-cleaved Fiberscope was employed for all subsequent *in vivo* recordings.

### *In vivo* structural imaging with the Fiberscope

We next verified that our Fiberscope platform could image enteric neurons and vasculature in the colon of lightly anesthetized mice. To assess whether the Fiberscope platform was sufficiently sensitive to detect fluorescence activity indicators, we imaged Calb2-GCaMP8s transgenic mice^16,17^, in which calretinin-expressing neurons (Calb2^+^) express fluorescent calcium ion (Ca^2+^) indicator GCaMP8s. Calb2^+^ neurons comprise 90% of submucosal neurons^3^ and 30-50% of myenteric neurons^18^. The Fiberscope was able to resolve individual ganglia and interganglionic fiber tracts (∼25 µm wide, **Fig. 2a**), and we confirmed that GCaMP8s was in Calb2^+^ neurons in postmortem tissue from an anatomically equivalent location in the colon (**Fig. 2b**).

**Fig 2:**
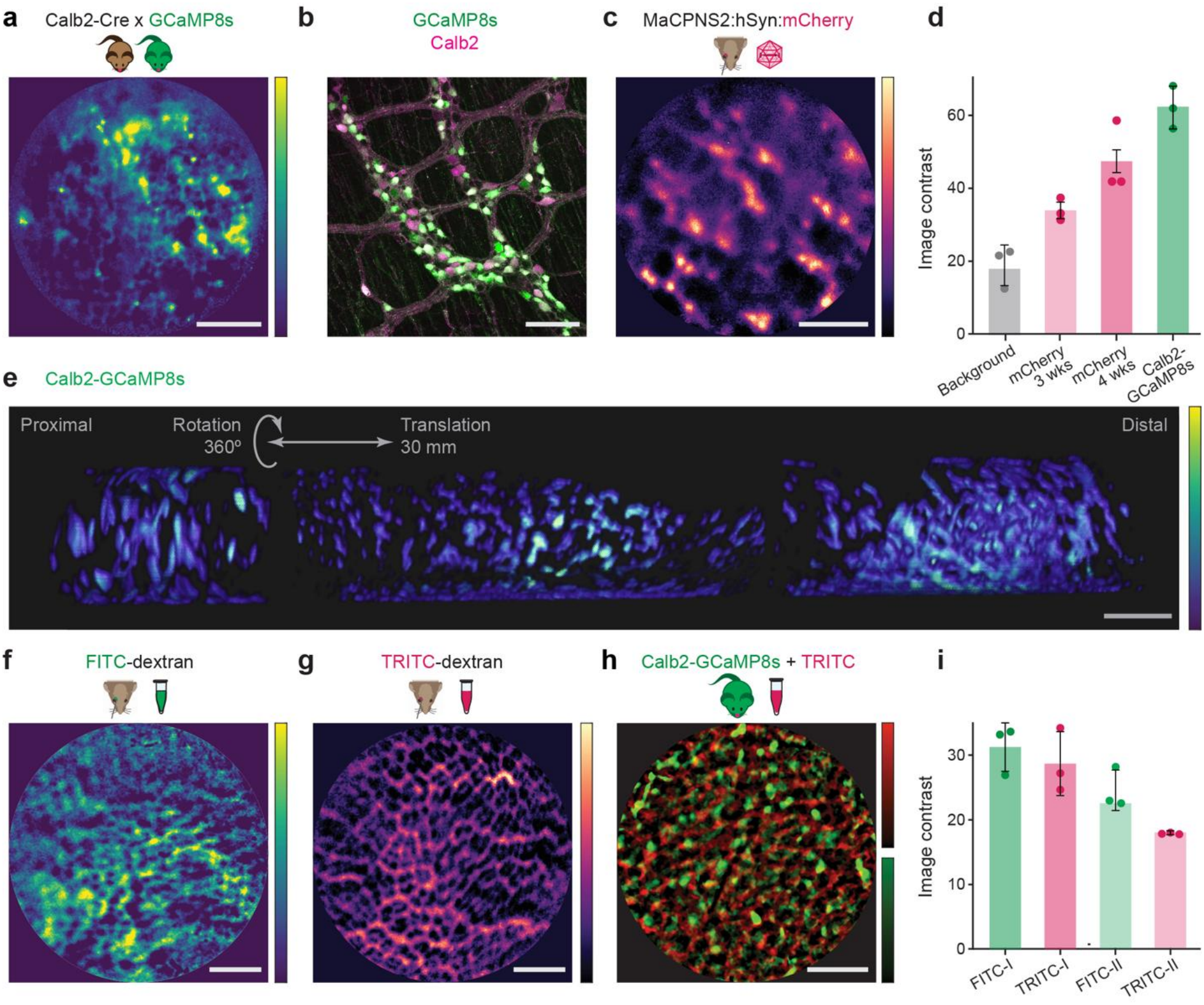
Endoscopic imaging of neuronal and vascular signals *in vivo*. **a,** Fiberscope imaging of neurons in mice expressing GCaMP8s in Calretinin (Calb2) neurons. Scale bar, 500 µm. **b,** *Ex vivo* imaging of colon tissue from a Calb2-GCaMP8s mouse confirming co-localization of GCaMP8s and Calb2 in neurons. Scale bar, 100 μm. **c,** Fiberscope imaging of colonic neurons expressing mCherry under pan-neuronal synapsin (hSyn) promotor. Scale bar, 150 μm. **d,** Quantification of absolute signal contrast in colonic imaging data without fluorophore expression, expression of mCherry in colonic neurons at 3 or 4 weeks following systemic viral transduction, and expression of GCaMP in Calb2^+^ neurons in a transgenic line (*n* = 3). Bars, mean; error bars, s.d. **e,** Volumetric reconstruction of 360° view across 2 cm colon length in a Calb2-GCaMP8s mouse. Scale bar, 1 mm. **f,** Fiberscope imaging of colonic microvasculature immediately following systemic FITC-dextran injection. Scale bar, 400 μm. **g,** Fiberscope imaging of colonic microvasculature immediately following systemic TRITC-dextran injection. Scale bar, 400 μm. **h,** Dual-color fiberscope imaging of colonic neuronal (Calb2-GCaMP8s) and vascular (TRITC) signals. Scale bar, 400 μm. **i,** Absolute signal contrast recorded in vascular imaging data (FITC, TRITC) using single-color (I) or dual-color (II) microscope modes (*n* = 3). Bars, mean; error bars, s.d.

Given that transgenic models may not be uniformly accessible, we investigated whether the Fiberscope could image virally delivered fluorescent probes. Wild type mice were systemically (retro-orbitally) injected with the peripheral nervous system targeted adeno-associated viral (AAV) vector MaCPNS2^19^ to achieve broad ENS expression of the red fluorescent protein mCherry (**Fig. 2c**, MaCPNS2-hSyn-mCherry, 5 × 10^11^ vgc), and the Fiberscope was applied to track changes in fluorophore expression over 5 weeks (Fig. S9). The Fiberscope additionally permitted imaging of Ca^2+^ sensors (GCaMP8s) virally delivered under hSyn and CAG promoters (Fig. S10), which highlights the utility of this platform to visualize the activity of molecularly distinct cell classes.

Fluorophore expression in transgenic mice was brighter and more stable than in mice transduced with AAVs (**Fig. 2d**, Fig. S10). Although a single 3.14 mm^2^ FOV captured ∼10 – 60 ganglion-like structures in Calb2-GCaMP8s mice encompassing ∼2 – 5 Calb2^+^ neurons, the rotary junction enabled imaging of the entire colon circumference and length up to 2 cm (**Fig. 2e**, Fig. S11).

We next assessed whether the Fiberscope could visualize colonic vasculature. Retro-orbital injections of fluorescein isothiocyanate (FITC) dextran (λ_em_ = 520 nm, molecular weight, MW = 4 kDa) or tetramethylrhodamine isothiocyanate (TRITC) dextran (λ_em_ = 570 nm, MW = 4 kDa) revealed capillary beds supplying blood to colonic crypts^20^ (**Fig. 2f-g**, Fig. S12). A combination of spectrally distinct fluorophores permitted simultaneous visualization of collocated vasculature (labeled by TRITC or FITC) and enteric neurons (e.g. expressing GCaMP8s or mCherry) (**Fig. 2h**, Fig. S13-14). Although using the Fiberscope in dual-color mode introduced some loss in image contrast for either fluorophore compared to single-color mode operation, the overall performance remained sufficient to reliably visualize both red and green channels (**Fig. 2i**).

### *In vivo* functional imaging with the Fiberscope

We next applied the Fiberscope to monitor the activity of Calb2^+^ enteric neurons in Calb2-GCaMP8s transgenic mice. During these recordings, the Fiberscope was kept at a single location and spontaneous activity of Calb2^+^ enteric neurons was monitored for up to 5 minutes (Supporting Videos 1, 2).

Since colon tissue was not restrained during imaging, local motility was observable in all recordings. To separate motility contributions from neuronal activity, we developed a nonlinear motion extraction algorithm that determines the frame-by-frame displacement of the colon and subtracts this motion from the GCaMP8s fluorescence recording (**Fig. 3a, Supplementary Note 1**, Supporting Video 3, Methods). Briefly, the algorithm first identified regions of interest (ROIs) in all *N* frames of a given recording and then calculated a displacement vector field ΔXY across all consecutive frames (*n*, *n*+1) separated by inter-frame intervals ΔT. The recording was then divided into temporal blocks based on the rate of displacement change (representing high and low motility periods), and the frames were realigned within each block through an inverse spatial transformation. The blocks were then further aligned via secondary transformations (*J*) resulting in a stationary ROI map with preserved temporal fluorescence fluctuations. Concomitantly, the frame-by-frame displacement vector maps were used to calculate local colonic movement (Fig. S15). This non-linear motion detection algorithm allowed for near-complete elimination of motion artifacts in GCaMP8s recordings (Fig. S16-17). Additionally, control experiments were performed in mice broadly expressing a static fluorophore mCherry in enteric neurons. Motion-corrected ROIs showed stable fluorescence across the recording, indicating measured fluorescence changes are not the result of motion artifacts (Fig. S18). Furthermore, the absence of stimulus-dependent fluorescence changes confirmed that excitation light itself did not induce neuronal activation under our imaging conditions (Fig. S19).

**Fig 3:**
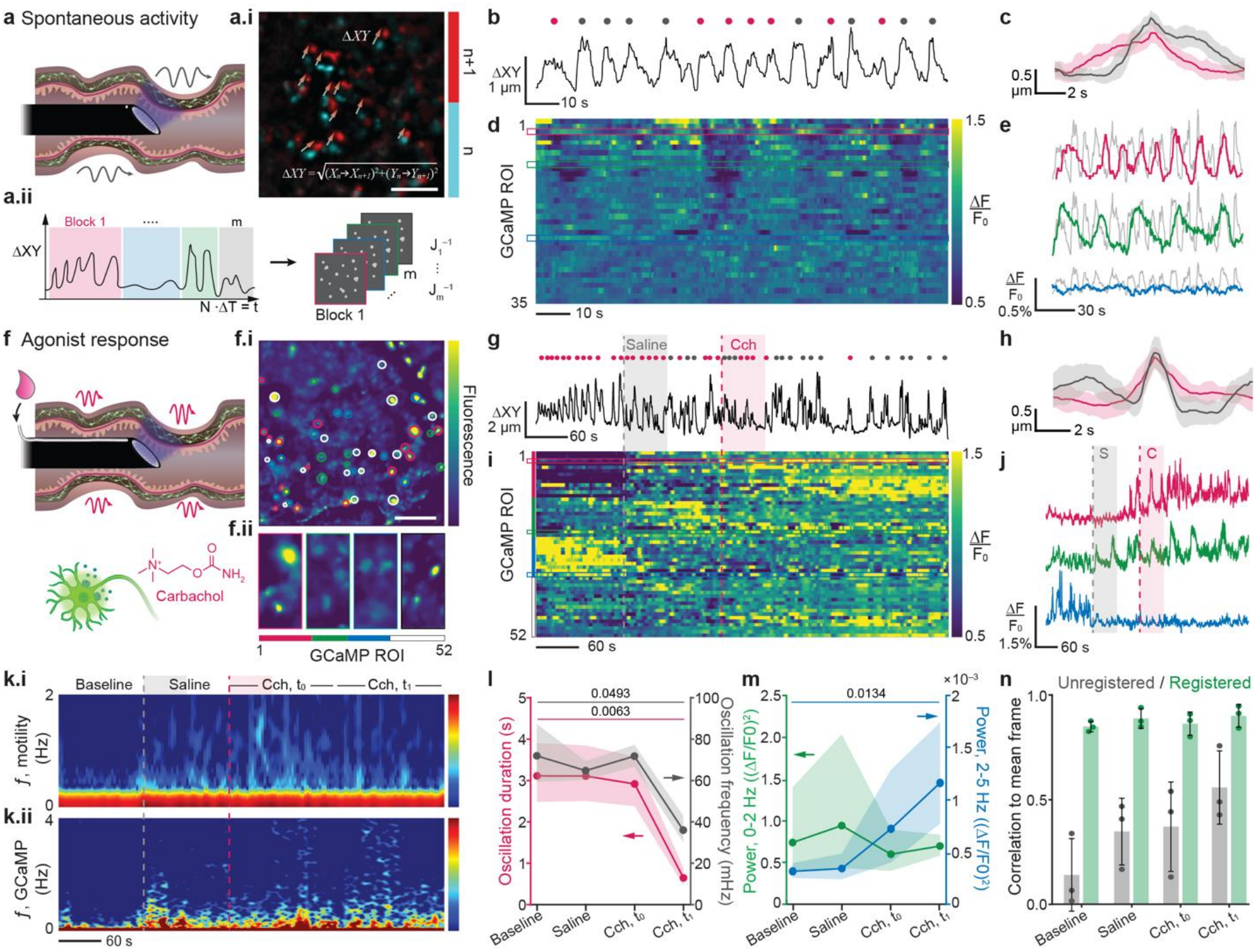
Functional imaging of colonic physiology. **a,** Spontaneous inter-frame (*n* → *n*+1) motion due to colonic motility is represented by a 2D displacement field, ΔXY (**a.i**), which is used to perform frame-by-frame image registration (**a.ii**). Scale bar, 250 μm. **b,** Tracking 2D displacement fields over time reports patterns in local colonic motility. **c,** Principal component analysis identifies distinct amplitudes and durations of motility waveforms. Lines, mean; shaded regions, s.d. **d**, A GCaMP8s fluorescence heat map of motion-corrected putative neural regions of interest (ROIs). **e,** Individual GCaMP8s traces from (d) are distinct from the concurrent motility waveform (gray traces). **f,** Saline and carbachol (Cch) infusion through the Fiberscope microfluidic channel during imaging identified motion-corrected putative neural ROIs (magnified in **f.ii**). Scale bar, 250 μm. **g,** Motility trace before, during, and after saline and Cch infusion. **h,** Averaged motility waveforms as identified from (g) by principal component analysis. Lines, mean; shaded regions, s.d. **i,** Concomitant GCaMP8s signals sorted by latency to activation and corresponding to ROIs shown in (f). **j,** Individual traces from (i) indicate distinct functional responses to saline (S) and Cch (C). **k,** Spectrogram of motility (**k.i**) and GCaMP8s dynamics (**k.ii**) during baseline, saline, and Cch infusion, where the latter is split into early (t_0_ ∈ 0-120 s after Cch infusion) and delayed (t_1_ ∈ 120-360 s after Cch infusion) responses (*n* = 3). **l,** Response of oscillation duration and frequency to pharmacological perturbation (*n* = 3). Lines and markers, geometric mean; shaded regions, s.d. Duration: Lognormal repeated measures (RM) (*F* = 23.93, Geisser-Greenhouse *P* = 0.0227, DF = 11) with post-hoc two-tailed Dunnett’s multiple comparisons test showing decreased event duration 120-360 s after Cch infusion (p = 0.0063). Frequency: Lognormal RM ANOVA (*F* = 17.20, Geisser-Greenhouse *P* = 0.0142, DF = 11) with post-hoc two-tailed Dunnett’s multiple comparisons test showing decreased frequency 120-360 s after Cch infusion (*P* = 0.0493). **m,** Variation in power for higher and lower GCaMP8s frequency bands (*n* = 3). Markers, geometric mean; shaded region, s.d.. Lognormal RM ANOVA (*F* = 6.324, Geisser-Greenhouse *P* = 0.1058, DF = 11) with post-hoc two-tailed Dunnett’s multiple comparisons test showing increased power in the 2-5 Hz frequency band 120-360 s after Cch infusion (p = 0.0134). **n,** Comparison of the similarity between each individual frame in imaging datasets to an average frame, prior to and following motion correction. Bars, mean; error bars; s.d.

In a representative recording, the motion extraction algorithm revealed rhythmic motility patterns (oscillations) represented by XY displacement with typical rates between 80 – 130 mHz (**Fig. 3b**). Multiple identified types of colonic motility are believed to have different roles in digestion^21^. We applied a clustering method that identified two patterns of oscillations differing in amplitude (1.2±0.26 µm vs 0.81±0.38 µm) and duration (5.0±1.5 s vs 4.3±0.41 s) (**Fig. 3b-c**). These oscillation patterns were distinct from concurrent Ca^2+^ activity in Calb2^+^ neurons (**Fig. 3d-e**). Consistent with the heterogeneity of Calb2^+^ neurons^22^, we observed divergent activity patterns across ROIs within a given FOV. The disparate dynamics of the example ROIs in **Fig. 3e** likely reflect functionally distinct Calb2^+^ neuron subpopulations that have been reported to sense cytokines^23^, increase secretions^24^, and perform excitatory or inhibitory motor control^25,26^.

In addition to monitoring spontaneous function, we also observed motility and neuronal activity changes in response to intraluminal infusion of the muscarinic and nicotinic receptor agonist carbachol (Cch) (100 µM) via the Fiberscope’s microfluidic channel (**Fig. 3f**). After a period of sustained activity (t_0_), infusion of Cch reduced the oscillation rate (from 73 to 36 mHz, **Fig. 3g**) and oscillation duration (from 3.2 to 0.67 s, **Fig. 3h**) within minutes following infusion onset (t_1_). Furthermore, we identified three distinct subpopulations of neuronal ROIs, as specified by their GCaMP8s response to mechanical (saline) and chemical (Cch) stimuli: (1) ROIs, activated by chemical stimuli (13/52, red); (2) ROIs inhibited by mechanical stimuli (11/52, green); and (3) ROIs activated by the mechanical stimuli (11/52, blue) (**Fig. 3i-j**). The rest of the detected ROIs did not exhibit significant changes from baseline GCaMP8s dynamics (17/52, grey). Functionally distinct ROI clusters appeared to lack clear spatial relationships (**Fig. 3fi-fii**).

Frequency analysis of contractile activity revealed a shift from rhythmic to burst-like motility dynamics (**Fig. 3ki**, Fig. S20). This transition manifested in a reduced duration of contractions and a lower average frequency within minutes following Cch infusion (**Fig. 3l**). Concomitantly, spectral analysis of GCaMP8s dynamics in Calb^2+^ neurons showed a significant increase in a higher frequency activity (2-5 Hz) following Cch infusion (**Fig. 3kii,m**). Cch was previously shown to cause rapid initial contractions followed by a minutes-long increase in tone in mouse colon muscle preparations^27^, while the effect of Cch on phasic motility patterns has not been reported. Furthermore, our findings are consistent with prior observations of a decreased frequency of phasic motility patterns following acetylcholine or bethanechol infusion in *ex vivo* preparations^28^. For these recordings, we verified that our image registration algorithm successfully increased frame-to-frame correlation (**Fig. 3n**).

### Capturing physiological changes in a model of colitis

Local inflammation can induce long-lasting changes in enteric neuron activity^29^. Since the ENS controls gastrointestinal secretions, motility, and blood flow, alterations to ENS signaling may contribute to GI conditions such as irritable bowel syndrome. Here, we applied the Fiberscope to monitor enteric neuron activity, motility, and vascular dynamics during colitis and recovery using the dextran sodium sulfate (DSS) model^30^ (**Fig. 4a-c**). Seven-day exposure to 3% DSS in drinking water yields an inflammatory response that manifests in weight loss (down ∼10%) and gross alterations in GI morphology, which return to baseline after 2 weeks (**Fig. 4b-c**). Given this timeline, we characterized vascular architecture, motility, and ENS dynamics in Calb2-GCaMP8s mice over 22 days. TRITC-based vascular imaging was conducted on d1, d8, and d22, while motility and ENS Ca^2+^ signaling were recorded daily between d1-d10, and then on d11, d13, d15, d17, d20 and d22.

**Fig 4:**
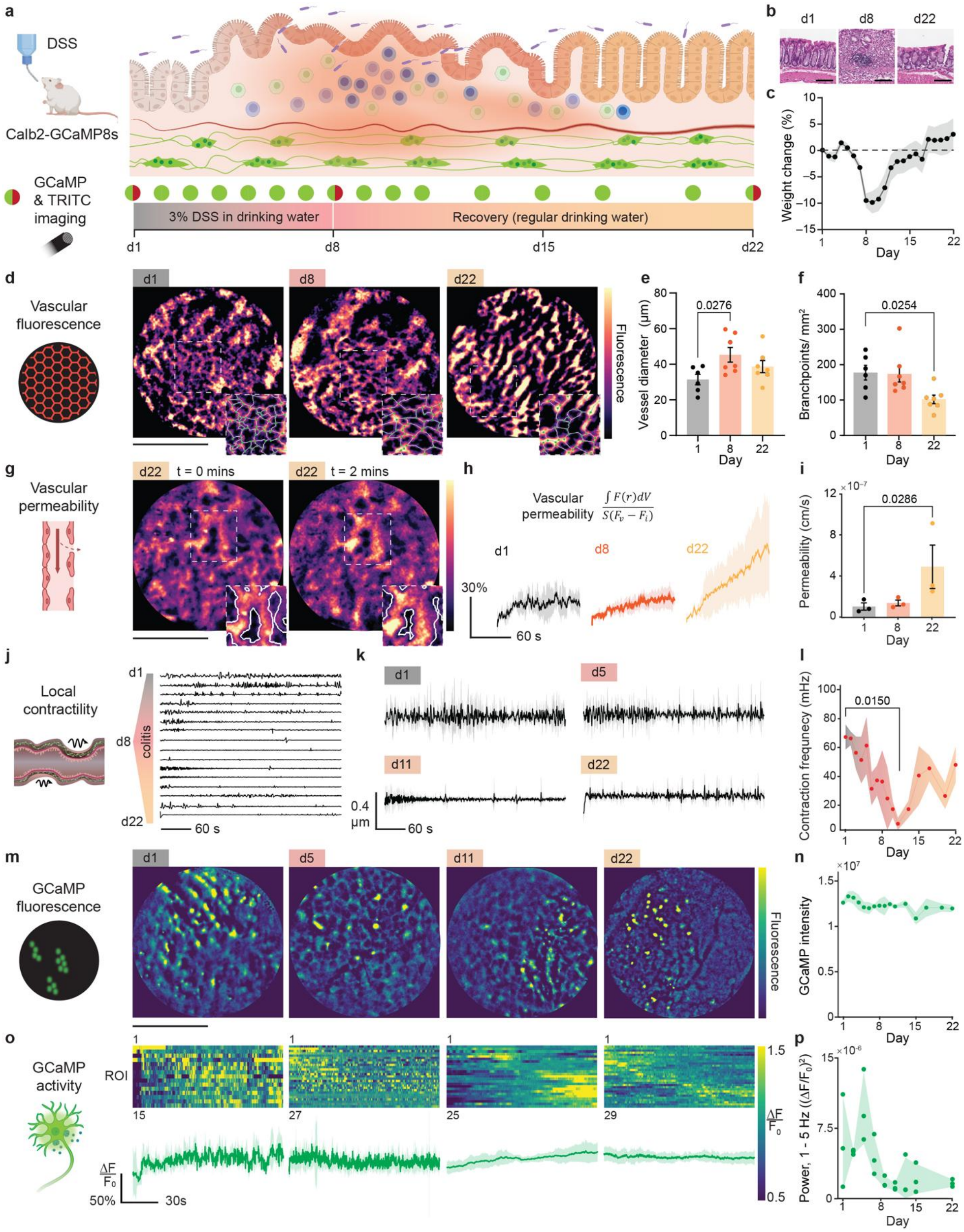
Capturing colitis pathology with the Fiberscope. **a,** Overview of DSS colitis induction, resolution, and endoscopic imaging procedure regularity. **b,** Colon hematoxylin and eosin stain showing samples from baseline (d1), during colitis (d8) and after weight recovery (d22). Scale bar, 200 μm. **c**, Weight changes over colitis time course (*n* = 8). Line and markers, mean; shaded regions, standard error of the mean (s.e.m.). **d,** Colonic microvasculature visualized immediately following systemic TRITC injection at consistently scaled fluorescence intensity. Insets, skeletonization with branchpoints marked for indicated ROI. Scale bars, 1 mm. **e,** Vessel diameter at different points during colitis model (*n* = 6, 7, 7 for d1, d8, and d22, respectively). Bars, mean; error bars, s.e.m. One-way ANOVA (*F* = 3.645, *P* = 0.0482) with follow up two-tailed Dunnett’s multiple comparisons test showing increased vessel diameter during colitis (d8, *P* = 0.0276). **f**, Vessel branchpoints per 1 mm^2^ (*n* = 6, 7, 7 for d1, d8, and d22, respectively). Bars, mean; error bars, s.e.m. One-way ANOVA (*F* = 5.054, *P* = 0.0189) with follow up two-tailed Dunnett’s multiple comparisons test showing decreased vessel branchpoint density after a 2-week recovery from colitis (d22, *P* = 0.0254). **g**, Representative TRITC images at t = 0 min and t = 2 min following injection. Scale bar, 1 mm. Insets, vascular segmentation mask overlaid for indicated ROI. **h,** Dye fluorescence leakage from intravascular to extravascular space at d1, d8, and d22 (*n* = 3). Lines, mean; shaded regions, s.d. **i,** Vascular permeability calculated from (h, *n* = 3). Bars, mean; error bars, s.d. Friedman test (χ² = 6.000, *P* = 0.0278) with follow up Dunn’s multiple comparison test showing increased permeability at d22 (*P* = 0.0286). **j,** Representative motility traces from one mouse for each colitis study time point. **k,** Average motility traces on d1, d5, d11 and d22 (*n* = 4). Lines, mean; shaded regions, s.d. **l,** Summary of contraction frequencies extracted from daily motility traces over colitis study time course (*n* = 4). Markers, mean; shaded region, s.e.m. Friedman test (χ² = 23.45, *P* = 0.0750) with follow up Dunn’s multiple comparison test showing decreased motility on day of maximum morbidity (d11, *P* = 0.0150). **m**, Colonic plexus structure visualized through GCaMP8s-expressing Calb2 neurons at d1, d5, d11, and d22. Scale bar, 1 mm. **n,** GCaMP8s fluorescence over experimental timeline (*n* = 4). Markers, mean; shaded region, s.d. **o,** Colonic Calb2+ neuron GCaMP8s dynamics at d1, d5, d11, and d22 points shown in (m). Top: Heat maps displaying putative neural ROIs for 1 mouse. Bottom: Average of ROIs. Line, mean; shaded region, s.d. **p,** Summary of frequency domain changes in Calb2-GCaMP8s activity across all time points of colitis study (*n* = 3). Markers, mean; shaded region, s.e.m.

Increased TRITC fluorescence was observed during colitis and recovery, suggesting local dilation or chronic remodeling of vasculature due to inflammation (**Fig. 4d**, Fig. S21-22, Supporting Videos 4-6). Indeed, average vessel diameter increased significantly during active colitis (day 1: 31±3 µm, day 8: 45±4 µm, day 22: 39±3 µm; *n* = 6-7 mice) (**Fig. 4e**). In contrast, the complexity of vascular networks as quantified by branchpoint density remained stable between d1-d8 but reduced significantly following the recovery period (d22) (**Fig. 4f**). To quantify vascular permeability, we tracked diffusion of TRITC into the extravascular space immediately following (≤10 s) and 120 s after retro-orbital injections (**Fig. 4g-h**). Vascular permeability continued to increase during weight recovery (**Fig. 4i**), consistent with prior observations of increased vascular permeability markers even after restoration of endothelial tight junctions in a colitis model^31^.

Colonic motility decreased during colitis but began to return to baseline following DSS removal from drinking water (**Fig. 4j-l**, Fig. S23). Notably, although colonic tissue histologically recovered by day 22, contractile activity failed to return to baseline in 2/4 mice (d1: 65±15 mHz; d22: 45±22 mHz; *n* = 4). We corroborated this change in an *ex vivo* colon motility assay (Fig. S24). To probe whether these effects were accompanied with changes in ENS dynamics, we characterized Calb2^+^ GCaMP8s dynamics. Although the average GCaMP8s fluorescence remained stable throughout the experiment (**Fig. 4m-n**, Fig. S25), functional changes accompanied the disease progression and recovery (Fig. S26). Prior to the onset of colitis and early in the disease progression, Calb2^+^ dynamics exhibited rhythmicity in a characteristic 1-5 Hz frequency range (d1 and d5, **Fig. 4o**, Supporting Video 7). However, these dynamics transitioned to uncoordinated large-scale GCaMP8s fluorescence changes represented by the decrease in the power within the 1-5 Hz frequency band at the peak of acute pathology (d11, **Fig. 4p**, Supporting Video 8). The power in the 1-5 Hz band remained blunted even after removal from DSS and through weight recovery (**Fig. 4o-p**, Supporting Video 9). These changes in Calb2^+^ neuron dynamics could, in part, contribute to the observed decreases in colonic contractility, as subpopulations of these neurons regulate motility. Partial motility recovery despite sustained ENS alterations could be attributed to compensatory contributions from extrinsic innervations^32^, increased food intake^33^, or recovery of smooth muscle function^34^.

Alterations in ENS activity following recovery from colitis have previously been observed in a 2,4,6-dinitrobenzene sulfonic acid model, where *ex vivo* calcium imaging revealed higher amplitudes of myenteric neuron responses to electrical stimuli. However, changes in spontaneous activity were not reported^35^.

### Outlook

Our minimally invasive non-surgical Fiberscope platform enabled simultaneous monitoring of motility, neurophysiology, and vascular dynamics in the mouse colon *in vivo* during short imaging sessions spanning the course of inflammation and recovery. In a colitis model we observed increased blood vessel permeability, decreased motility, and decreased Calb2^+^ neuron activity. Some changes persisted even after weight recovery, indicating that transient inflammatory attacks can have long-lasting effects on colon physiology, potentially contributing to chronic GI conditions. Given that Calb2^+^ neurons form a functionally and molecularly heterogeneous population, our observations invite further investigation of specific enteric neuron dynamics in disease models, potentially revealing novel therapeutic targets for GI disorders. In the future, the Fiberscope platform may be adapted to other luminal organs through procedural alterations or implanted ports (Fig. S27). Continued advances in printed optics may further enable depth-specific imaging with single-cell resolution. Since signal collection takes advantage of targeted expression of fluorophores, optical imaging can also be extended towards fluorescent microbes^36^, immune cells^37^, pH^38^ or temperature sensors^39^. The Fiberscope stands to advance our mechanistic understanding of GI physiology and the contribution of the ENS to gut health and disease.

## Acknowledgements

This work made use of the MRSEC Shared Experimental Facilities at MIT, supported by the National Science Foundation under award number DMR-1419807. We thank the Koch Institute’s Robert A. Swanson (1969) Biotechnology Center for technical support, specifically Tissue Processing and Preclinical Imaging and Testing facilities. We also thank Dr. Isabella Fallon, Karen Pang, and Dr. Sharmelee Selvaraji for thoughtful feedback and manuscript review.

## Author Contributions

T.M.C., G.E. and P.A. designed the study. T.M.C and G.E. designed and fabricated the Fiberscope system. T.M.C. and E.J.F. fabricated and characterized multifunctional fibers. K.N. and E.V.P. produced gene delivery vectors. G.E. and S.M. created Calb2-GCaMP8s mice and supported animal breeding and housing. G.E., N.B., J.S., and A.W. performed tissue analysis. G.E., T.M.C., and Z.A.S. adapted and characterized colitis model for the experiments in this study. G.E. and T.M.C. collected all in vivo imaging data. T.M.C. developed image and video processing pipeline for dynamic fiberscope imaging of vascular permeability, motility, and activity indicator fluorescence. G.E. developed analysis pipeline for organ bath motility assays and vascular structure. G.E. performed statistical analysis. T.M.C. and G.E. analyzed all data with the input of Z.A.S. and P.A. All authors contributed to writing of the manuscript.

## Data availability

All the data that support the findings of this study are available within the Article and its Supplementary Information.

## Code availability

The fluorescence image and video analysis code developed for this study is available via the GitHub repository (https://github.com/cannontm/Fiberscope).

## Methods

### Device fabrication

#### Cleaved endoscope

The cleaved endoscope was fabricated by combining a commercial fiber bundle (Asahi Kasei) with a thermally drawn polymer jacket containing a peelable microfluidic channel. The preform for the endoscope jacket was assembled by consolidating a polycarbonate (PC) rod (McMaster-Carr) that had been machined with a channel to accommodate the fiber bundle with a PC microfluidic channel. The microfluidic channel was separated from rest of the jacket with a thin layer of styrene-ethylene-butylene-styrene (SEBS) elastomer (Kraton), allowing the channel to be peeled away for facile connection with the syringe pump. The preform was thermally drawn in a three-zone furnace set to temperatures of 125 °C, 250 °C, and 80 °C to reduce the cross-sectional diameter of the preform by a factor of 10 and produce a final cross-sectional dimension of 2.2 x 2.5 mm. After drawing, the 2.0 mm diameter fiber bundle was inserted into the center of the jacket, then cleaved and manually polished at a 45° angle to enable signal collection from the colon wall.

### Lensed endoscope

The housing for the lensed endoscope was 3D printed (Stratasys MediJet) and defined with spacing for achromatic microlenses (2 mm diameter, focal length 4 mm, Edmund Optics) and a 45° rod mirror (2 mm diameter, Edmund Optics), as well as a port for accommodating a 0.3 mm thermally drawn polycarbonate microfluidic channel. The fiber bundle was manually polished at both ends then inserted into the housing with the tip fixed at the back focal length of the optical microlens relay.

### Custom fiber bundle fabrication

Segments of commercial polymer optical fiber (2 mm diameter, PMMA core, fluoropolymer cladding, ESKA) were heat consolidated at 125 ° C into a 60-fiber array (see Fig S8) and thermally drawn in a three-zone furnace set to 140 ° C, 220 ° C, and 80 ° C to reduce cross-sectional diameter by a factor of 10. Segments of the drawn fiber were heat consolidated a second time (125 °C) into an 1800-fiber array and thermally drawn a second time using the same temperature parameters to further reduce cross-sectional diameter by a factor of 10-20.

### Epifluorescence microscope and data acquisition

The custom epifluorescence microscope included excitation sources for control and excitation light (blue: 470 nm fiber-coupled LED (Thorlabs) with 470/22nm excitation filter (Semrock), or 470 nm laser (Laserglow Technologies); green: 565nm fiber-coupled LED (Thorlabs) with 560/40 nm excitation filter (Chroma)). Blue and green excitation light entering the microscope through step-index multimode optical fibers (0.6 mm core 0.5 NA, Thorlabs) was collimated (0.54 NA, 9.9 mm focal length, Thorlabs), combined using a dichroic mirror (center wavelength 498 nm, Semrock), and redirected towards the endoscope via a multi-band dichroic mirror (ZT 488/561, Chroma) and a 10X objective lens (Olympus). For dual-color imaging, an additional dichroic mirror (center wavelength 585 nm, Chroma) was used to split green (emission filter 525/50 nm, Semrock) and red (emission filter 630/75 nm, Chroma) emission channels into adjacent beams focused by a 125 mm tube lens (Thorlabs) onto the camera (FLIR, Blackfly BFS-U3-200S6M-C) for side-by-side imaging at a 10 Hz frame rate (0.1 s camera exposure time). The mirrors for the dual-color imaging setup are housed in a 3D printed extension (Stratasys Medijet 3D printer). Image acquisition is controlled using custom software (Python).

### Data analysis

All endoscope image processing was performed in Matlab (Mathworks). Prior to analysis, videos were pre-processed to remove artifacts, enhance contrast, and correct for photobleaching (see Supplementary Note 1).

### Motility estimation

To estimate motion, first a hessian filter was applied to the videos to highlight ganglionic/vascular features. Then, the motion displacement vector was calculated by estimating the inter-frame ΔX and ΔY displacement fields using a non-parametric diffeomorphic registration algorithm based on Thirion’s demons algorithm^40^ and then using the distance formula to find combined displacement. More information can be found in **Supplementary Note 1**.

### GCaMP processing

To process GCaMP recordings, motion artifacts were first removed using a similar nonlinear registration algorithm to that used to estimate local motility. First, each recording was divided into blocks of equal frame number, as determined by the relative amount of motility present in the dataset. Within each block, each frame is registered to the first frame in the block. Once each frame has been registered in its block, the average frame of each block is calculated. The average frame of each block is registered to the first averaged frame. The displacement fields calculated by this registration algorithm are subsequently applied to each frame to correct for motion. More information can be found in **Supplementary Note 1**.

### Vasculature network analysis

Vasculature networks were characterized using standard image processing algorithms. First, a CLAHE filter was applied to highlight vascular features. For each image, a 0.32 mm^2^ region with prominent vascularization was selected for analysis. Images were binarized and skeletonized to create the vascular network. During binarization, morphological operations were applied to close gaps and prune spurious branches. After this automatic refinement, the meshes underwent manual skeleton correction to close any remaining gaps in the mesh. From these refined meshes, branchpoint density was calculated. Vessel diameter was measured using the CLAHE-processed images, where diameter was measured perpendicular to the long axis of each vessel.

### Permeability

To extract vascular permeability from FITC/TRITC recordings, patterns of dye expression were compared over a two-minute time period following dye injection: immediately after and 2 minutes after injection. Dye expression imaged immediately after injection was used to create a segmentation mask that delineated intra- and extra-vascular spaces. This segmentation mask was overlayed over the dye expression 2 minutes after injection to quantify dye diffusion during this time period.

### Benchtop studies

#### Optical characterization: spectral signal-to-noise ratio (SNR) and crosstalk

Samples containing green and red fluorescent microspheres (Cospheric) were imaged using the cleaved fiber bundle endoscope and custom dual-color epifluorescence microscope setup. The SNR of the green or red emission channel was calculated as the average fluorescence intensity of image regions containing fluorescent beads with emission corresponding to that emission channel, divided by the average signal from regions lacking any (red or green) fluorescent bead signal. The spectral crosstalk of the green emission channel was calculated as the average fluorescence intensity of image regions containing green fluorescent beads in the green emission channel, divided by the signal from the same region in the red emission channel copy of the image. Similarly, the spectral crosstalk of the red emission channel was calculated as the average fluorescence intensity of image regions containing red fluorescent beads in the red emission channel, divided by the signal from the same region in the green emission channel copy of the image. Three samples were used to determine average signals and standard deviation.

### Optical characterization: inter-core crosstalk

A custom optical setup was used to visualize the amount of optical crosstalk between adjacent cores of the endoscope fiber bundle. A single-mode fiber (Fiber Instrument Sales) was used to relay light from a 470 nm laser source to a lens relay (8 mm, 13 mm focal lengths, Thorlabs) producing a 15 µm diameter beam for coupling into individual fiber bundle cores at the distal endoscope facet. A 3-axis fiber launch stage (Thorlabs) was used to translate the input beam for coupling into adjacent bundle cores. A 20X objective lens was used to focus an image of the proximal endoscope facet onto the microscope system camera (FLIR). Data were acquired for excitation coupling into 26 spatially disparate bundle cores. Crosstalk was quantified as the ratio of the light intensity in the central core to that of the light intensity bleed-through into successive neighboring cores, out to a maximum radial extent of 4 cores away.

### Optical characterization: fiber bundle and lensed assembly transmission

Net optical transmission through the standalone angle-cleaved fiber bundle, as well as the fiber bundle coupled to lensed housing designed for 1X and 2X optical signal magnification, were measured and compared to theoretical values. Experimental measurements coupled an input beam of known optical intensity (as measured using a free space power meter, Thorlabs PM400) into the proximal end of the fiber endoscope device and used the free space power meter to measure the light intensity exiting the distal end of the endoscope device. Theoretical comparisons accounted for optical loss due to numerical aperture (NA) mismatch, the presence of cladding about each fiber bundle core, Fresnel reflections at interfaces, and intrinsic optical loss along the fiber bundle. Measurements were repeated for blue (470 nm) and green (565 nm) input light.

### Optical characterization: depth-of-focus (DOF) analysis

A high-resolution two-photon polymerization 3D printer (UpNano, NanoOne) was used to print a 3D resolution target with microscale features using a fluorescent resin substrate (UpPhoto). The resolution target was imaged using blue (470 nm) excitation light using the fiber bundle endoscope device and custom epifluorescence microscope system. The lateral resolution of resolution target features was quantified for features situated at varying depth from the distal tip of the endoscope device, with features at a depth of 0 µm in contact with the endoscope tip. The lateral resolution of the resolution target features was quantified as full-width half maximum (FWHM) based on a Gaussian fit to lateral extent. The increase in FWHM feature diameter with feature depth was fit as a linear relationship based on the tangent of the collection angle set by the fiber NA. Analysis was repeated for data to which a depth-of-field extension (eDOF) algorithm had been applied as described previously; briefly, the signal within each segmented fiber bundle core was used to calculate the ratio of the light intensity confined to the central 4 pixels (3.5 µm) of the bundle core to the light intensity contained within the central 14 pixels (∼12.5 μm). The resulting eDOF image was used to recalculate the FWHM feature size versus feature depth. Theoretical comparisons for initial, eDOF, and lensed endoscope data were calculated based on system NA and the relationship *R*(*z*) = *z* tan Θ*_NA_*, where z is the feature depth and R(z) is the feature size.

### Fluidic channel characterization

A syringe pump (New Era Pump Systems, Inc) set to 50, 100, or 200 µL/minute injection rate was used to push a saline bolus through the endoscope microfluidic channel. The distal tip of the endoscope was placed over a high-resolution balance (OHAUS) and the rate of fluid delivered through the distal tip was recorded videographically as the weight accumulation of saline into a reservoir over time.

### Mechanical characterization

Bending stiffness of a 2 mm diameter polymer optical fiber (FiberFin, FF-SK-40) was compared to silica fiber (ThorLabs, FP1000URT) using dynamic mechanical analysis. Testing spanned frequencies relevant to colonic motility and probe insertion (0.5–50 Hz). Measurements were conducted in single cantilever mode (10 mm sample length, 0.1 N deflection amplitude) on a TA Instruments Discovery Q850 Dynamic Mechanical Analyzer.

### Adeno-associated viruses (AAV) production, delivery, and imaging

The triple-transfection approach (in HEK293T cells) was used to package genes of interest in viruses for systemic delivery^41^. See Table 1 for list of plasmids. AAV titers were measured with a Takara Bio AAV real-time PCR titration kit (#6233). For delivery, AAVs were diluted in sterile PBS up to a volume of 100 µL and then retro-orbitally injected. Subsequently, mice either underwent 10-minute long endoscopic imaging sessions for the next 5 weeks to track target gene expression (mCherry) or underwent calcium imaging 3-4 weeks after injection (jGCaMP8s).

**Table 1:** Plasmids used during study.

| **Name** | **Source** | **Comment** |
|---|---|---|
| pUCmini-iCAP-AAV.MaCPNS2 | Addgene #185137 | Gift from Viviana Gradinaru |
| pHelper | Cell Biolabs, Inc |  |
| pGP-AAV-CAG-FLEX-jGCaMP8s-WPRE | Addgene #162380 | Gift from GENIE project |
| pAAV-hsyn-mCherry | Addgene #114472 | Gift from Karl Deisseroth |

### Animal studies

#### Animals

Wildtype (C57BL/6J), Calb2-IRES-Cre, and GCaMP8s (TIGRE2-jGCaMP8s-IRES-tTA2-WPRE) mice were purchased from Jackson Laboratory. Calb2-IRES-Cre and GCaMP8s mice were crossed to obtain Calb2-Cre-GCaMP8s mice, which express the calcium indicator GCaMP8s in Calb2+ enteric neurons. During experiments, mice were aged between 6-12 weeks. Both male and female mice were used.

## Ethics

All animal studies were approved by the Institutional Animal Care and Use Committee (IACUC) at MIT under protocol 2506000815. Animals were given *ad libitum* access to standard laboratory diet and water unless actively undergoing the DSS colitis paradigm. Animals were housed in a temperature and humidity-controlled environment with a 12-hour reverse light/dark cycle.

## Endoscope procedure

For recording sessions, mice were anesthetized with isoflurane (initiation = 3%; maintenance = 1-1.5%), then placed in a supine position on the endoscope stage. During imaging, anesthesia plane was maintained using a nose cone, and depth of anesthesia was monitored using the pedal withdrawal reflex. A water-based lubricant was applied externally to the mouse’s rectum. A 24G gavage needle attached to a syringe was inserted to a depth of ∼2 cm into the distal colon and used to deliver a 100 µL bolus of sterile saline to induce fecal output. Afterwards, the lubricated endoscope probe was inserted ∼2 cm into the distal colon for imaging.

## In vivo pharmacological manipulation and recording

100 µL of stimulant (carbachol – 100 µM or saline volume control) were introduced into the colon lumen using the endoscope’s microfluidic channel. A syringe pump was used to control flow rate (100 µL/min). A delay of 3 minutes was used between boluses.

## Vasculature imaging

To mark vasculature, 100 µL of FITC-Dextran (4 kDa) or TRITC-Dextran (4 kDa) was retro-orbitally injected in anesthetized mice. After injection, the endoscope probe was immediately inserted into the distal colon for imaging. To calculate vascular permeability, vasculature was imaged for 5 minutes, then the excitation light was turned off for 5 minutes to minimize photobleaching. After 5 minutes, the excitation light was turned on again to image how much of the dye had escaped into the extravascular space.

## DSS model

To induce DSS colitis in mice, mice were dosed with 3% DSS in drinking water for 7 days, after which they were returned to normal water for 2 weeks. DSS dose was titrated to achieve acute, recoverable morbidity and avoid mortality. Normal chow was maintained. During this time, colonic motility, enteric neuron activity, and vascular permeability was tracked using endoscopic imaging (motility and enteric neuron activity: d1-11, 13, 15, 17, 20, 22; vasculature: d1, 8, 22). Animal weight was measured daily to monitor disease impact.

## Tissue processing, staining, and imaging

For the DSS study, mice were euthanized before, or either 8 or 22 days after the initiation of DSS colitis. For biocompatibility verification, mice were euthanized after their 5^th^ once-weekly colonoscope imaging session and compared to naïve (non-scoped) mice. To verify viral expression, mice were euthanized 2, 3, 4, or 5 weeks after retro-orbital injection. Colons were excised and their luminal contents were removed using cold PBS. Tissue was fixed for 2 hours (immunofluorescence staining) or 24 hours (hematoxylin and Eosin staining). Fixed tissue was cut along the mesenteric boundary and then pinned flat in PBS on dental wax-lined petri dishes for 24 hours.

For whole-mount immunofluorescence images, the muscle (containing the myenteric plexus and muscle vascularization) was peeled away from the mucosa (containing the submucosal plexus and epithelial vascularization)^42^. Tissue samples were washed 3 x 10 minutes in PBS, permeabilized in 1% PBS-Triton (PBS-T) for 1 hour, then blocked in 3% donkey buffer serum (DBS) in 1% PBS-T for 1 hour. Samples were stained with a selection of the following unconjugated primary antibodies: chicken anti-GFP 1:500, Abcam, ab300643; goat anti-Calretinin 1:100, Swant, CG1; and rat anti-CD31 1:100, BD Pharmingen, 550274, diluted in 5% DBS in 0.1% PBS-T. Samples were stained overnight at 4 °C. The next day samples were washed 3 x 30 minutes with 3% DBS in 0.1% PBS-T, then stained with a selection of the following secondary antibodies: anti-goat IgG (H+L), Alexa Fluor 568, 1:1000, Invitrogen, A11057; anti-chicken IgY (H+L), Alexa Fluor 488, 1:1000, Invitrogen, A78948; and anti-rat IgG (H+L), Alexa Fluor 647, 1:1000, Invitrogen, A48272 diluted in 5% DBS in 0.1% PBS-T for 2 hours at room temperature followed by washing. Next, some samples were stained with a conjugated primary antibody (Anti-HuC/D Alexa Fluor 488: 1:500, Abcam, ab237234) overnight at 4 °C, then washed. Otherwise, all samples were stained with DAPI (1:20000, Invitrogen, D1306) for 30 minutes at room temperature, washed, then mounted on glass slides using paintbrushes and Fluoromount-G mounting medium (Invitrogen, Cat. No. 00-4958-02). Images were collected on a Leica Dmi8 confocal microscope (Leica Microsystems, Wetzlar, Germany). Aivia Software 14 (Leica Microsystems, Wetzlar, Germany) was used for automated cell count measurements. For visualization in Fig. 2b, image brightness was adjusted and a white overlay representing GCaMP8s and Calb2 colocalization was applied.

For histological analysis (hematoxylin and eosin staining), fixed and pinned tissue was prepared into swiss rolls^43^ and embedded in paraffin. Tissue samples were sliced into 5 um thick sections and stained with Hematoxylin and Eosin using an auto-stainer (Tissue-Tek Prisma, Sakura Finetek, USA). Brightfield images were obtained using an Aperio Digital Slide scanner. Morphological measurements were manually collected using ImageScope x64 software (Leica Biosystems, Nussloch, Germany).

To verify target gene expression in virally-injected mice, colon tissue was either processed as above (for whole-mount imaging of mCherry expression) or imaged directly after excision (for imaging of GCaMP8s expression). To verify GCaMP8s expression in virally-injected mice, after euthanasia colon tissue was immediately excised, cleaned, and placed within a circulating organ bath containing oxygenated (O2: 95%; CO2: 5%) Krebs solution (Sigma-Aldrich) maintained at 37 °C. Samples were cut from this tissue, opened, and pinned within a Sylgard-lined glass petri dish containing oxygenated Krebs solution for *ex vivo* fluorescence imaging (Olympus IX73).

## Organ bath assay

To measure colonic contractility *ex vivo*, mice were euthanized before, or either 8 or 22 days after the initiation of DSS treatment. Colons were excised and cleaned using cold, oxygenated Krebs buffer. The colon was then placed in an organ bath containing warmed (37 °C), oxygenated Krebs buffer circulating at 3.5 mL/min. Colons were acclimated to the bath for 30 minutes prior to the initiation of recording. The Gastrointestinal Motility Monitor (GIMM; Research and Development, St. Albans, VT, USA) was used to record motility and create spatiotemporal maps^44^.

## Statistics

Statistics were performed in Prism (GraphPad Software v.11.0.2) or Excel v.16

For the pharmacological manipulation assay (Fig. 3l-m), a lognormal repeated measures ANOVA with Dunnett’s multiple comparison posthoc test was used to determine statistical significance between baseline values and after pharmological manipulation. For determining statistical significance in vessel architecture DSS experiments (Fig. 4e-f), a one-way ANOVA was used with Dunnett’s multiple comparison posthoc test. For determining statistical significance in vessel permeability, a Friedman test with Dunn’s multiple comparison test was used (Fig. 4i). For determining statistical significance in colon motility during the DSS study (Fig. 4l), a Friedman test was used with Dunn’s multiple comparison test between baseline, the day of maximum disease burden, and the study endpoint.

