## Supplementary Information for "Fiber-Based Endoscopes for Non-Surgical Interrogation of Enteric Neurophysiology"

* Correspondence addressed to: T.M.C (tcannon@umn.edu) and P. A. (anikeeva@mit.edu)

### Supplementary Note 1 | Fluorescence signal processing

Videos collected with the Fiberscope were processed through a four-step pipeline: (1) Pre-processing for artifact and background removal, (2) estimation of motion associated with colon motility to inform motion correction, (3) image registration for motion correction, and (4) identification of neuronal regions of interest (ROIs) and normalized fluorescence change ($\Delta F/F$) calculation.

#### Step 1: Pre-processing for artifact and background removal

A 2D sigmoid function was applied to raw fiberscope videos to limit data processing field of view to the fiber bundle. For each frame, autocorrelation artifact removal was applied to remove pixels above a 0.99 threshold of similarity as compared to the mean frame. The video was corrected for photobleaching by being divided by the exponential decay curve. To remove background, correct for non-uniform illumination, and enhance local contrast, frame intensity was divided by a frame copy blurred via a gaussian filter ($\sigma = 41$ pixels, or 100 μm), followed by application of another local gaussian filter ($\sigma = 1 - 2$ pixels, or 2.5 - 5 μm) for smoothing. For processing, the dataset was remapped to 8-bit unsigned integer (uint8) datatype [0 255]. If a dataset intensity were to be compared to other datasets, pixel values were mapped based on mapping 255 to the highest $95^{th}$ percentile intensity across all datasets, otherwise, pixel values were mapped within individual datasets such that pixels at the $95^{th}$ percentile of intensity were mapped to 255.

#### Step 2: Displacement calculation for motion correction

From the artifact-corrected dataset, a 2D Wiener filter (kernel size = 41 pixels, or 100 μm) and Hessian transform (MATLAB function: fibermetric) was applied to emphasize fibrillar structures for motion correction. Using the transformed data, the $\Delta X$ and $\Delta Y$ displacement values between each pair of successive frames were found via nonlinear diffusion-based registration. Inter-frame displacement values were then converted from pixels to μm based on the known diameter of the fiber bundle. Estimated frame displacement was then used in subsequent processing steps to choose block size for registration.

#### Step 3: Image registration for motion correction.

Using pre-processed data, a 1.25 × 1.25 mm ROI in the center of the fiber bundle was selected to avoid edge artifacts at the fiber border. Additional contrast enhancement was applied to suppress low intensity features and emphasize high intensity features. The dataset was divided into blocks ranging in size from 10 – 50 frames based on the calculated frame displacement (larger block sizes for less motile videos, and smaller block sizes for more motile videos). Then, each frame $n$ for $m$ blocks was registered to the first frame in its block using nonlinear diffusion-based registration, building a block-based displacement field. This displacement field was applied to each block of the pre-processed dataset. Within each registered block, an average frame was found, and the average frame for each block was registered to the average frame of block 1 to build an inter-block displacement field. This displacement field was applied to all $n$ frames in the block-registered dataset. Finally, each frame was re-registered to the average profile of the registered dataset. The success of the image registration was assessed by visual inspection of the maximum intensity projection of the registered dataset and by quantifying SSIM score for each frame relative to the mean frame and comparing this score between the registered and unregistered dataset.

##### Step 4: identification of neuronal ROIs and ΔF/F calculation

In the registered datasets, putative neuronal ROIs were identified based on visual characteristics and manually selected. ΔF/F was calculated by finding the $90^{th}$ percentile intensity for each ROI for each frame *n* of the dataset, then subtracting the minimum value from the $90^{th}$ percentile intensity trace and dividing this result by the minimum to avoid corrupting otherwise stable ~minutes-long measurements by brief periods of motion-related noise[1–3]:

$$\frac{\Delta F}{F}(n) = \frac{F_{90}(n) - F_{min}}{F_{min}}$$

The ΔF/F dataset was then used for subsequent analysis of putative neuronal activity.

### Supplementary Figures

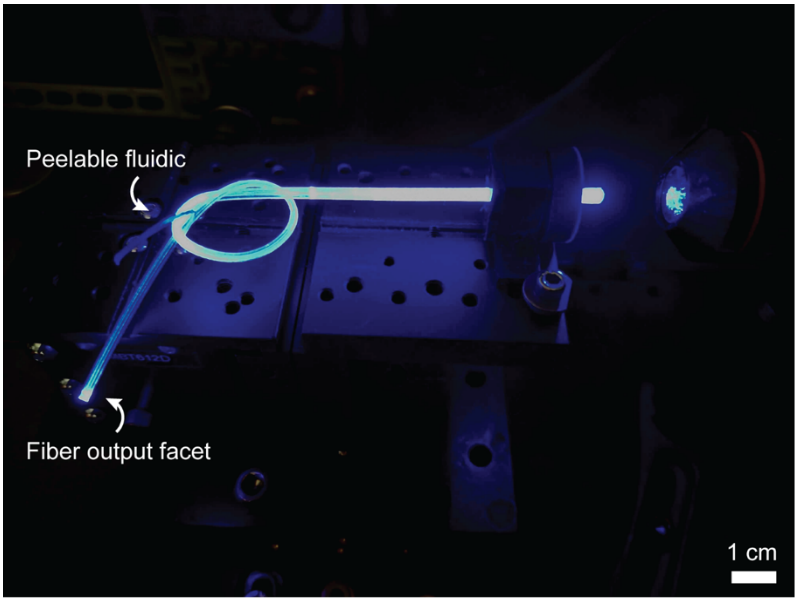


**Figure S1.** Integration of the fiber bundle within the thermally drawn jacket to incorporate the peelable fluidic channel. Assembly of the flexible device permits strong optical transmission at the tip despite substantial bending.

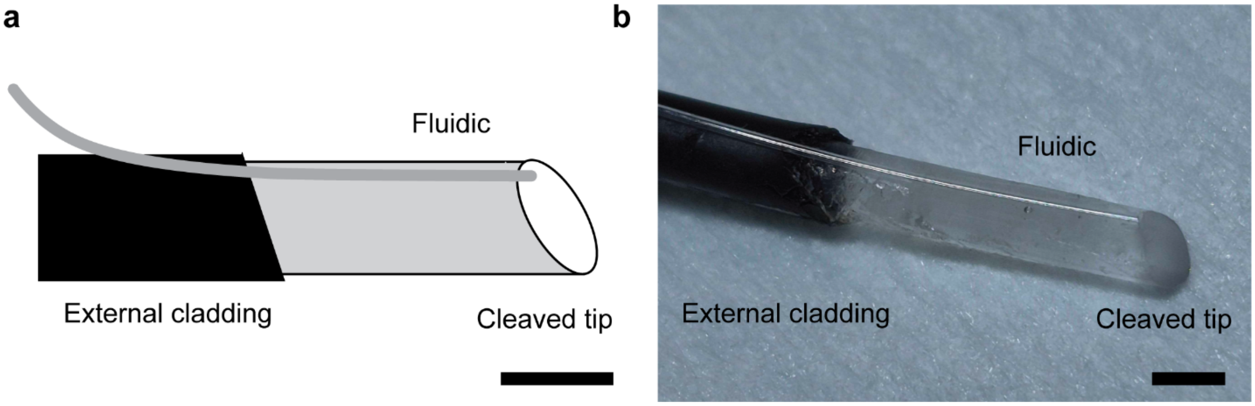


**Figure S2**. **a,** A bare multifunctional fiber is cleaved at a $45^{o}$ angle at the tip prior to polishing to permit side viewing into the colon wall in vivo, and the microfluidic channel is attached to the exterior and co-localized with the fiber tip for precise chemical stimulation. **b,** Photo of the assembled device tip. Scale bars, 2 mm.

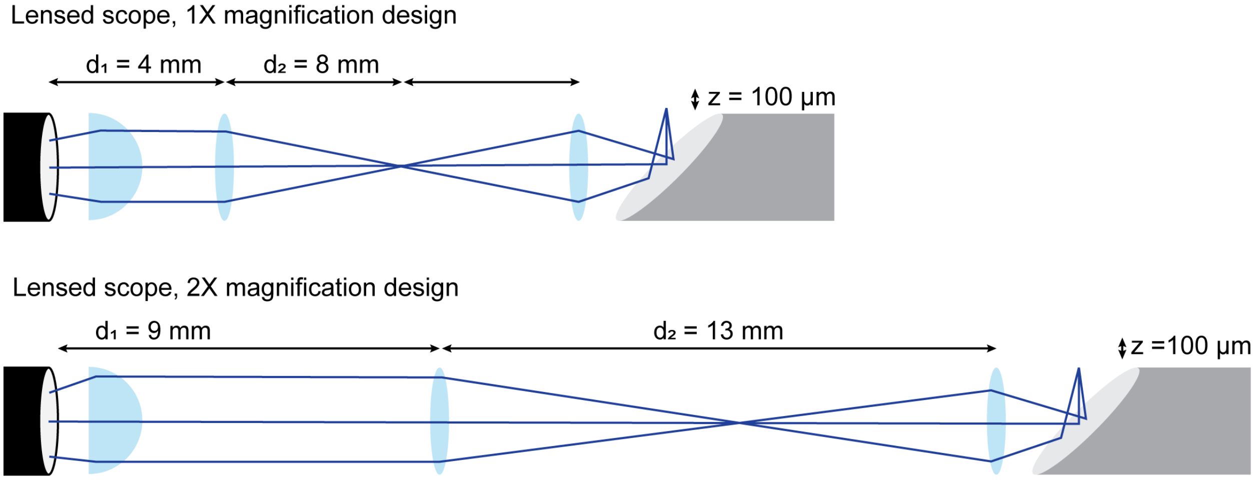


**Figure S3.** Optical diagram of lensed endoscopes for 1X and 2X magnification.

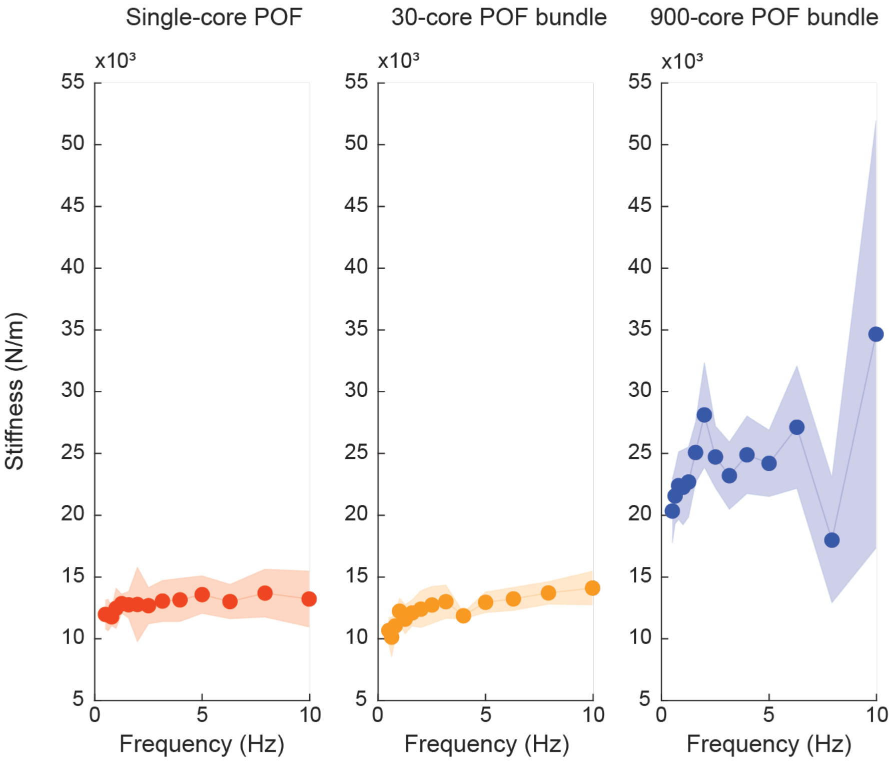


**Figure S4.** Dynamic mechanical analysis confirms that fiber stiffness is largely independent of the number of fiber cores within each polymer optical fiber bundle based on measurements in 3 representative fibers consisting of 1 core (3.14 $mm^2$ cross-sectional area), 30 cores (2.86 $mm^2$ cross-sectional area), and 900 cores (4.00 $mm^2$ cross-sectional area). ($n$ = 3 fibers). Markers, mean; shaded regions, s.d.

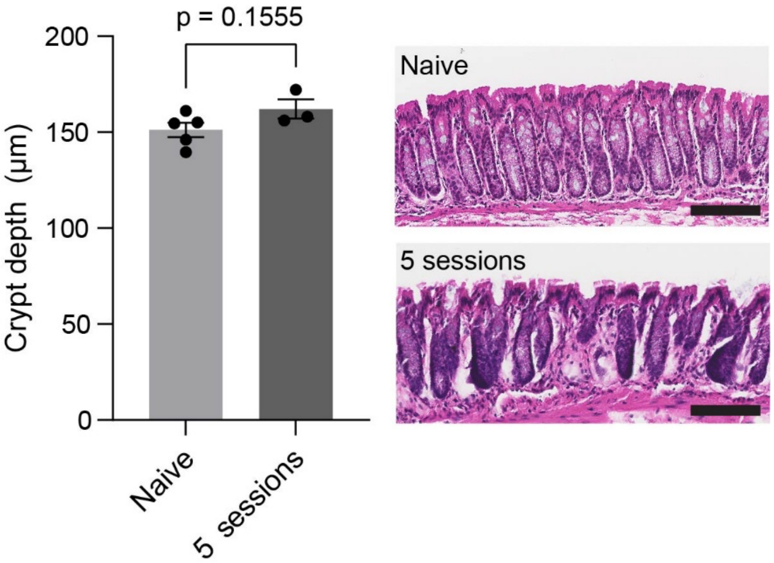


**Figure S5**: Histological comparison of colon tissue between naive mice and mice that underwent weekly imaging sessions for 5 weeks ($n$ = 5, 3 for naive and 5 session group, respectively). Scale bar, 100 µm. Bar, mean; error bar, s.e.m. Two-sided t-test with Welch’s correction (DF = 4.224).

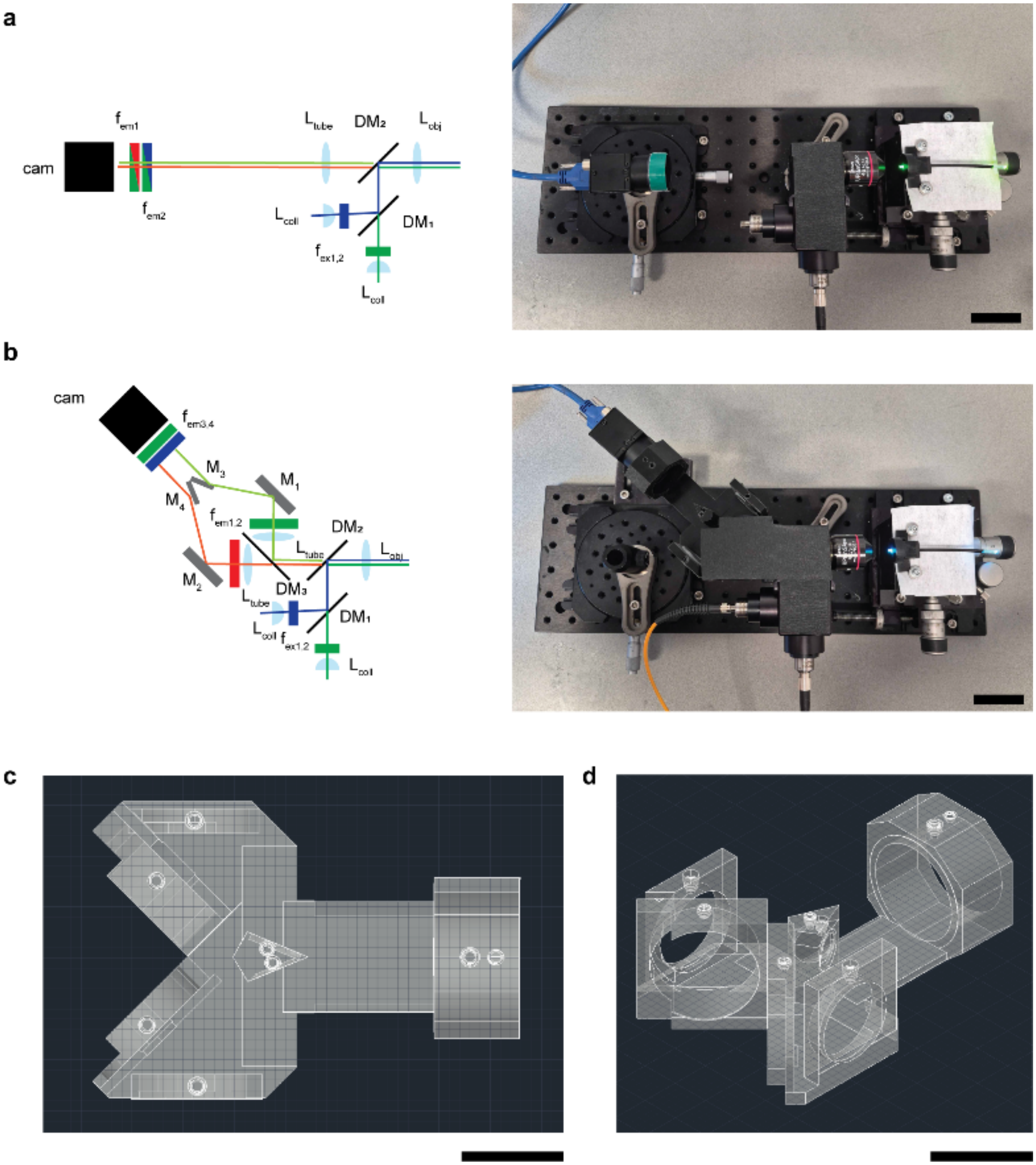


**Figure S6. a,** Microscope setup for single-color epifluorescence imaging. Scale bar, 25 mm. **b,** Microscope setup for dual-color epifluorescence imaging. Scale bar, 25 mm. **c,** Diagram from above of 3D-printed dual-color imaging extension. Scale bar, 25 mm. **d,** Side view of 3D-printed dual-color imaging extension. Scale bar, 25 mm. M = mirror, L = lens, DM = dichroic mirror, f = filter.

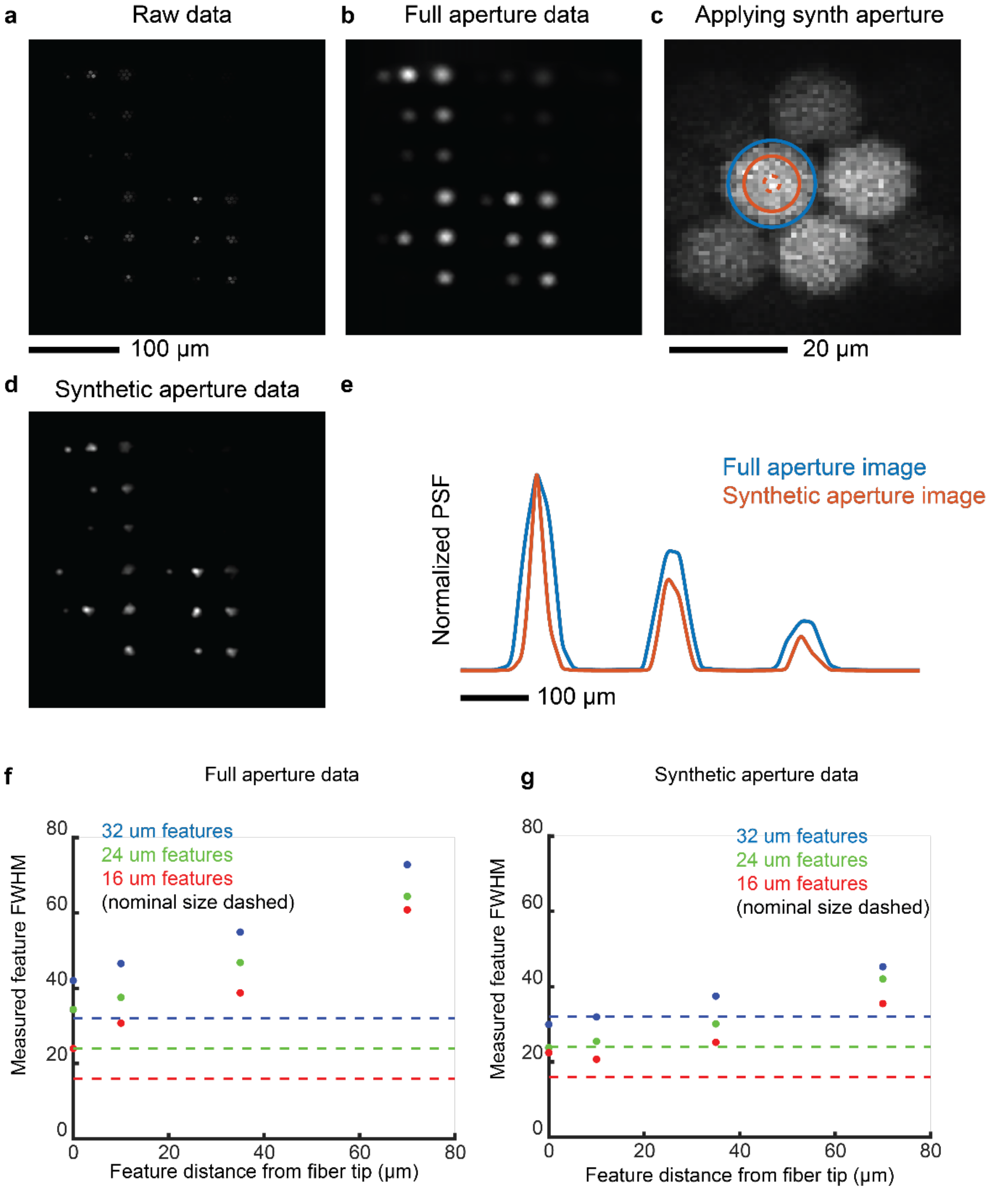


**Figure S7. a**, Fiber bundle imaging of a custom fluorescent 3D resolution target (see Fig. 1). **b**, Inter-core interpolation of fiber bundle imaging data using the full intensity of each fiber core to remove pixelation. **c**, Diagram of synthetic aperture approach to form a differential image of interpolated images using intensities summed over the full 9-pixel radius of each fiber core (blue circle), or fiber core intensities summed over a 7-pixel (red circle) or 2-pixel (red dashed circle) segmented radius. **d**, Differential synthetic aperture image produced from the subtraction of the 7-pixel radius interpolated image from the 2-pixel radius interpolated image. **e**, Comparison of feature widths using full-aperture (9-pixel) interpolated image to the differential synthetic aperture image. **f**, Increase in full-aperture data of apparent diameter of features of different diameters (16, 24, 32 μm) with increasing distance from the fiber tip, compared to nominal feature size (dashed lines). **g**, Synthetic aperture processing reduces the extent of apparent feature diameter increase with increasing distance from the fiber tip.

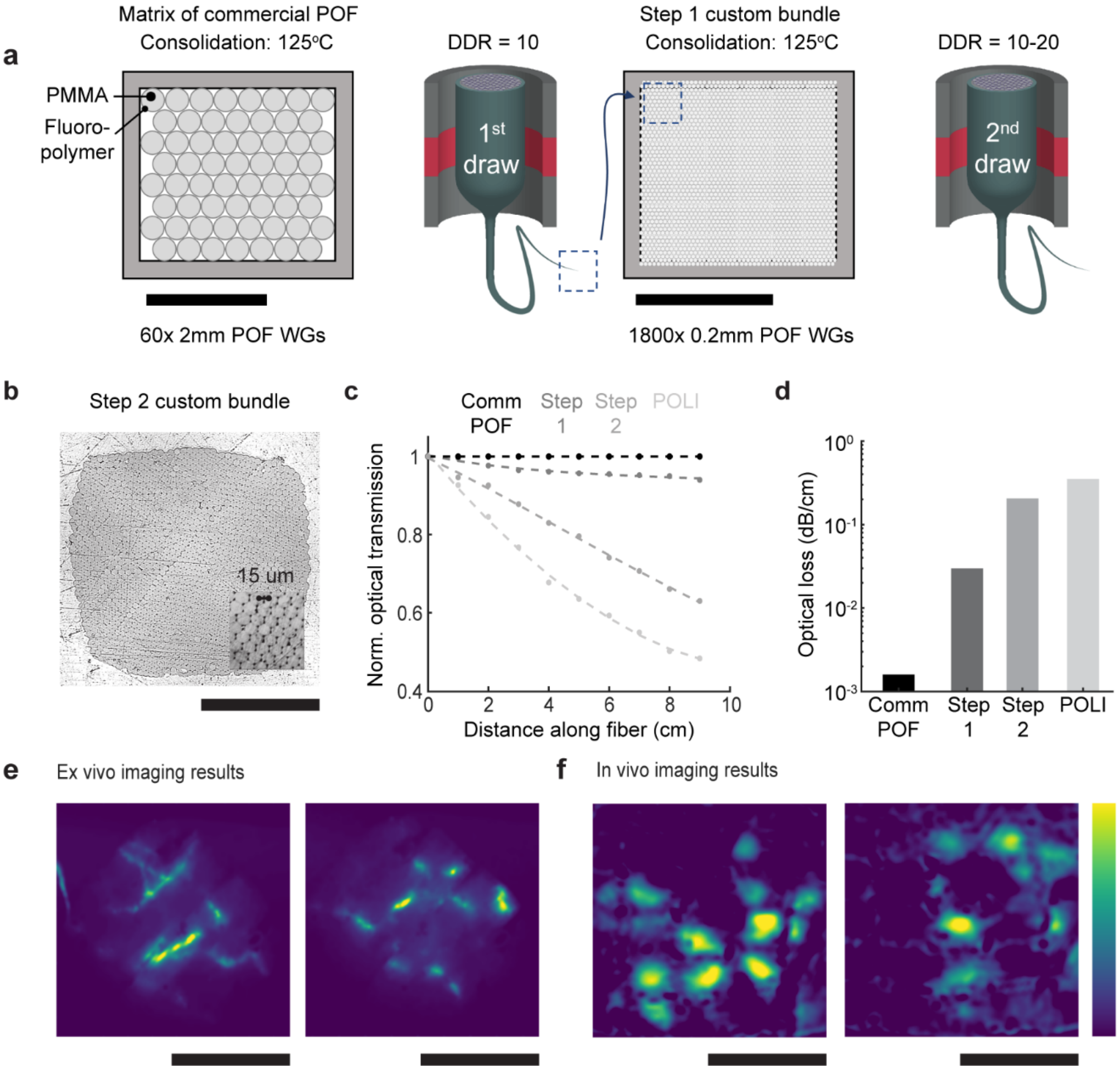

a
Matrix of commercial POF
Consolidation: 125$^o$C
PMMA
Fluoro-polymer
60x 2mm POF WGs
DDR = 10
1$^{st}$ draw
Step 1 custom bundle
Consolidation: 125$^o$C
1800x 0.2mm POF WGs
DDR = 10-20
2$^{nd}$ draw
b
Step 2 custom bundle
15 um
c
Comm POF
Step 1
Step 2
POLI
Norm. optical transmission
1
0.8
0.6
0.4
0
2
4
6
8
10
Distance along fiber (cm)
d
Optical loss (dB/cm)
$10^0$
$10^{-1}$
$10^{-2}$
$10^{-3}$
Comm POF
Step 1
Step 2
POLI
e
Ex vivo imaging results
f
In vivo imaging results

**Figure S8**. **a,** Fabrication of a custom 1800-core polymer optical fiber (POF) bundle. Initial fabrication steps consist of hot consolidation of a commercial POF and drawing this Step-1 60-core fiber to reduce total fiber diameter by a factor of 10. Subsequently, Step-1 bundles are transsected and consolidated together to produce a Step-2 1800-core fiber to be drawn down further by a factor of 10-20. Scale bars, 1 cm. **b,** Cross-section of a Step-2 custom polymer fiber with final inter-core pitch of 15.3 µm. Scale bar, 250 µm. **c,** Optical transmission was measured in commercial POF, Step-1 fibers, Step-2 fibers, and a previously developed POF (POLI) using the cut-back method. **d,** Summary of cut-back method data quantifies optical loss along each fiber. **e,** Representative imaging results of a fluorescent target. Scale bars, 250 µm. **f**, Representative imaging results of fluorescence arising from enteric neurons in mice captured in vivo. Scale bars, 250 µm.

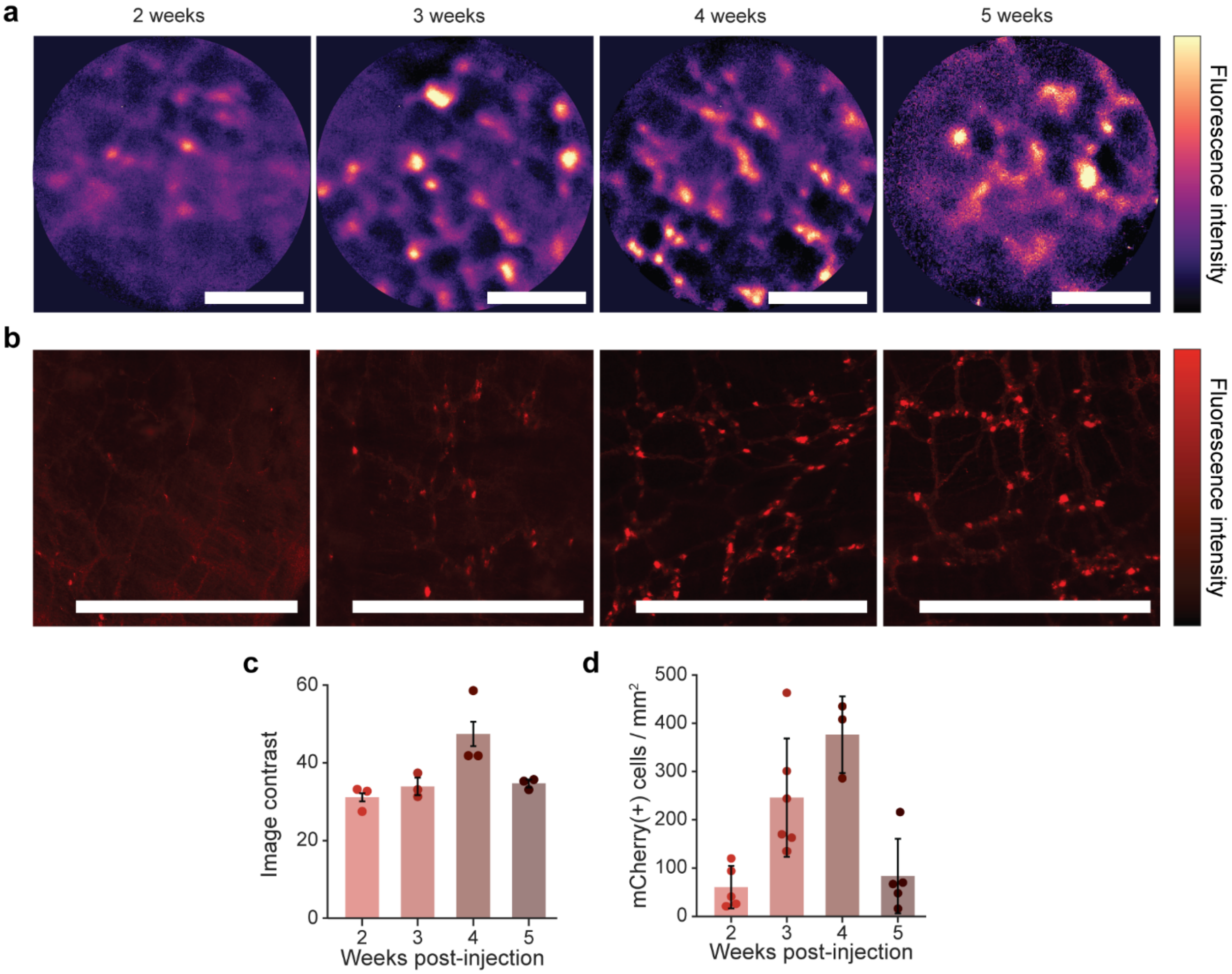


**Figure S9**. **a,** Representative colonic in vivo endoscopy images from an individual mouse at time points indicated following viral transfection delivered systemically by MaCPNS2:hSyn:mCherry. Fluorescence contrast scaled equivalently. Scale bars, 500 µm. **b,** Representative *ex vivo* confocal images from mice within the same cohort with tissue collected at time points indicated. Fluorescence contrast scaled equivalently. Scale bars, 500 µm. **c,** Quantification of image contrast in vivo at time points indicated in n = 3 mice. Bar, mean; error bar, s.d. **d,** Quantification of mCherry-positive ENS neurons from *ex vivo* confocal data at time points indicated for n = 5, 6, 3, 6 mice for the 2-, 3-, 4-, and 5-week groups, respectively. Bars, mean; error bars, s.d.

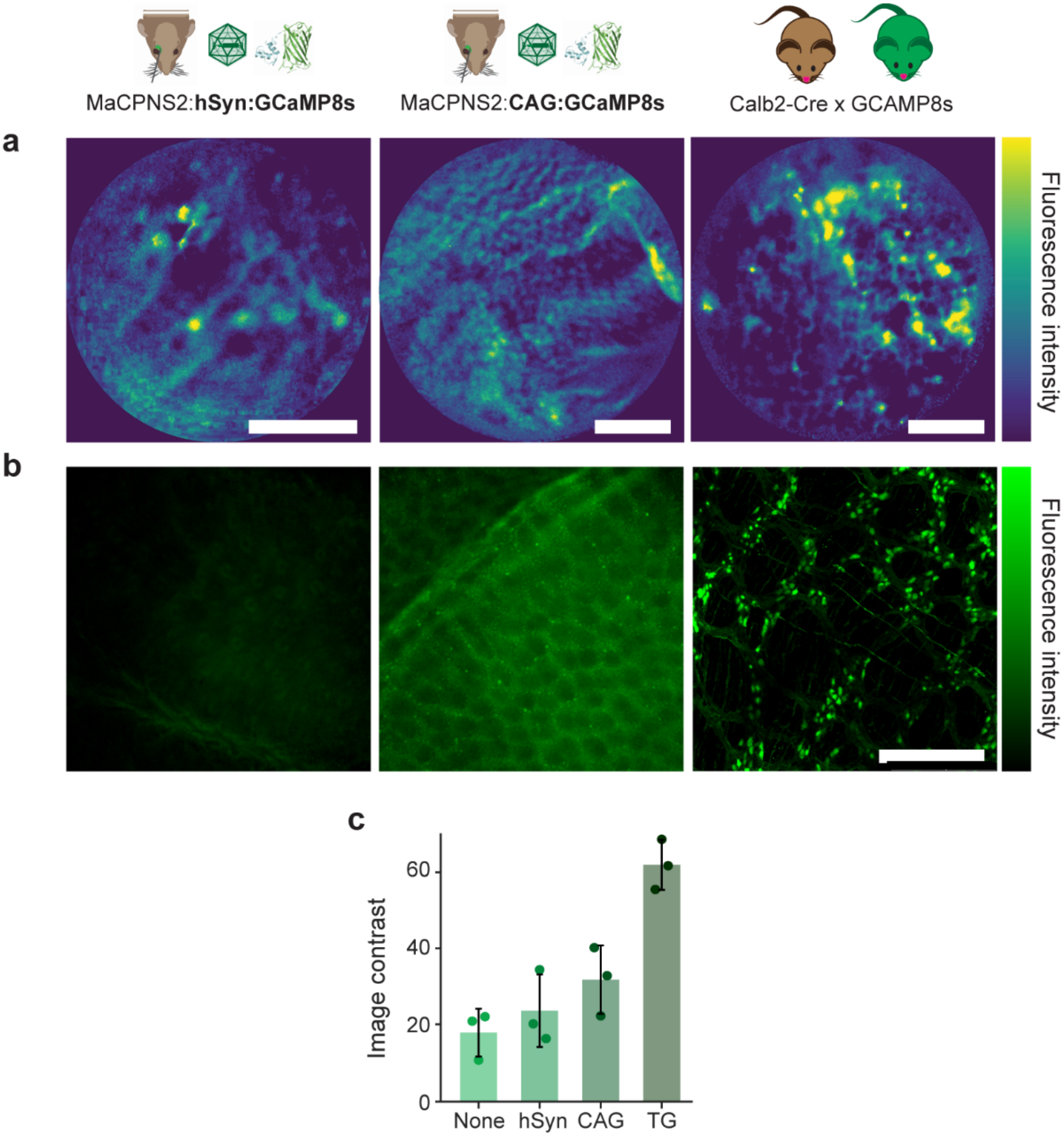


**Figure S10**. **a,** Representative images of GCaMP sensors expressed as captured by in vivo endoscopy, including viral expression driven by MaCPNS2 under hSyn and CAG promoters, and Calb2-Cre:GCaMP8s transgenic line. Fluorescence contrast scaled equivalently. Scale bars, 500 µm. **b,** Ex vivo fluorescent imaging of tissue samples collected from lines as indicated in a.

Fluorescence contrast scaled equivalently. Scale bars, 200 µm. **c,** Quantification of image contrast in vivo from n = 3 animals with the indicated contrast. Bars, mean; error bars, s.d.

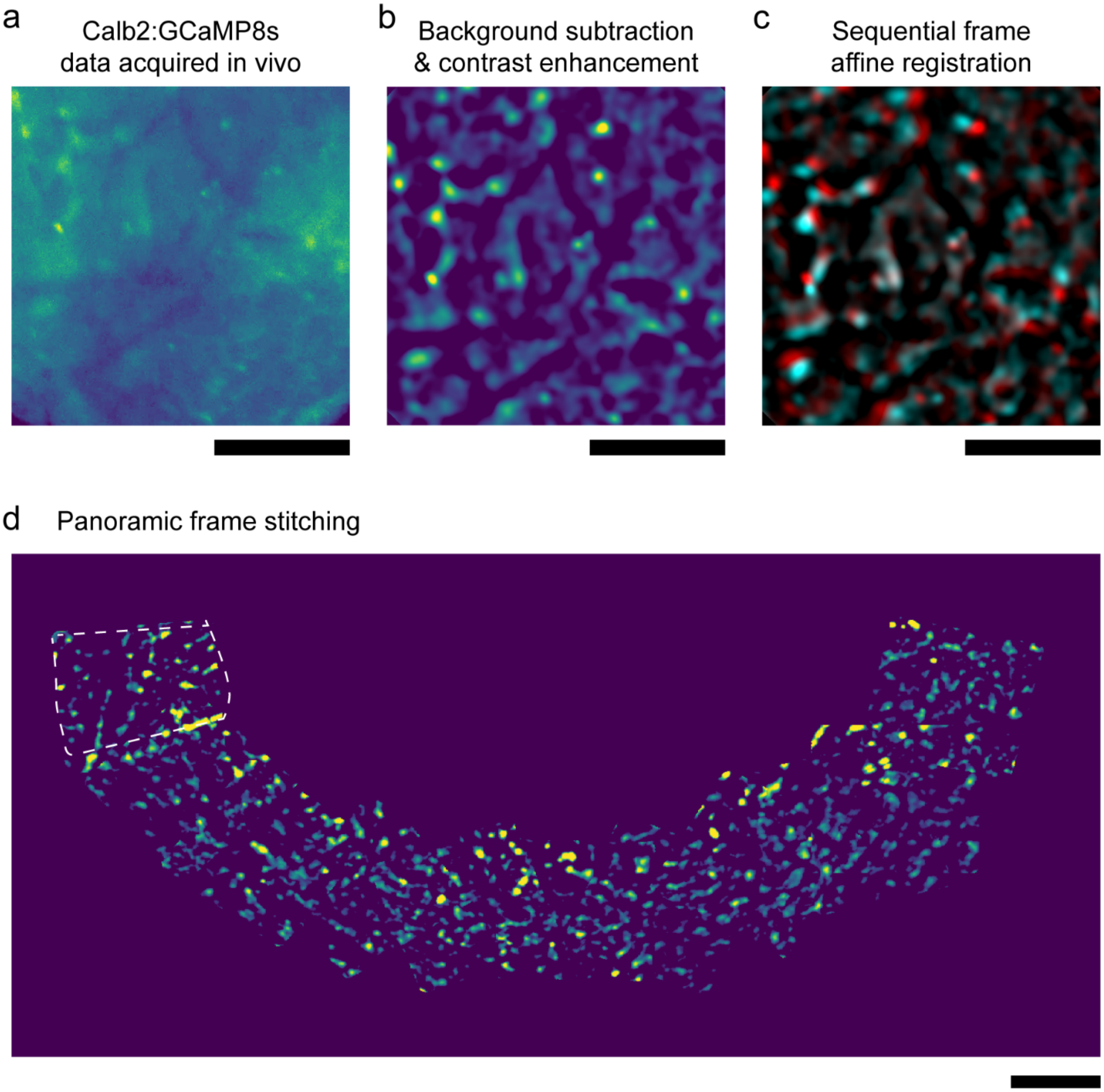


**Figure S11**. **a,** Representative image of GCaMP8s-expressing Calb2 neurons acquired in vivo during a pullback for volumetric reconstruction. **b,** Post-processing applied to remove background noise and enhance image contrast. **c,** Overlay of two consecutively acquired frames in a pullback dataset, with blue = frame $n$ and red = frame $n+1$. **d,** Result of image stitching during pullback to extend effective endoscopic field of view. Scale bars, 500 µm.

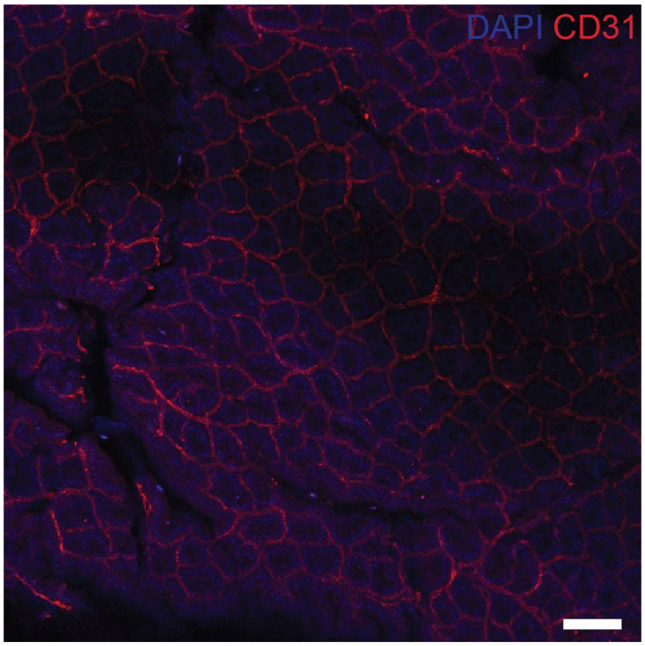


**Figure S12**. Representative image of colonic vasculature (red: CD31) supplying blood flow to crypts. DAPI (blue) marks cell bodies. Scale bar, 100 µm.

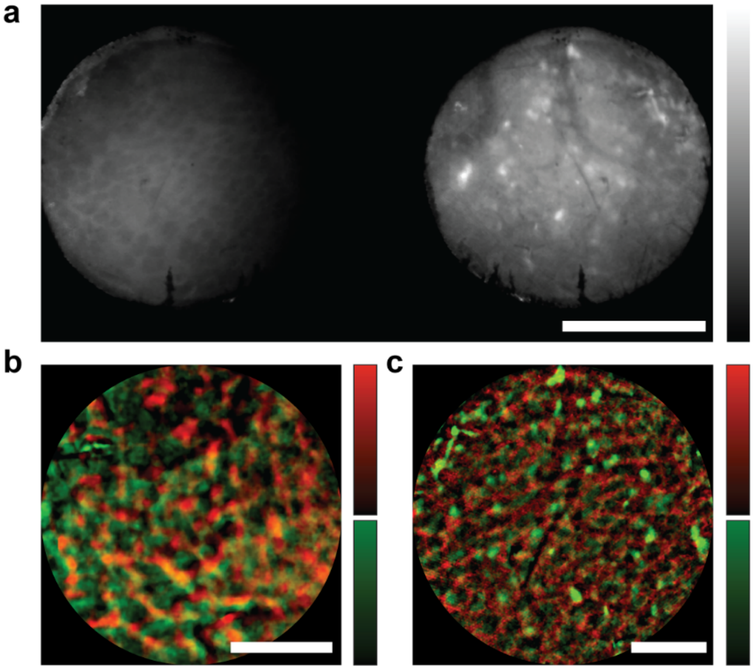


**Figure S13. a,** Raw imaging data from 2-color epifluorescence microscope setup showing spatial separation of red (left, TRITC) and green (right, GCAMP) imaging channels. Scale bar, 1 mm. **b,** Representative image from simultaneously acquired FITC (green, vasculature) and hSyn:mCherry (red, neurons) data following registration and channel overlay. Scale bar, 0.5 mm. **c,** Representative image from simultaneously acquired Calb2:GCaMP (green, neurons) and TRITC (red, vasculature) data following registration and channel overlay. Scale bars, 500 µm.

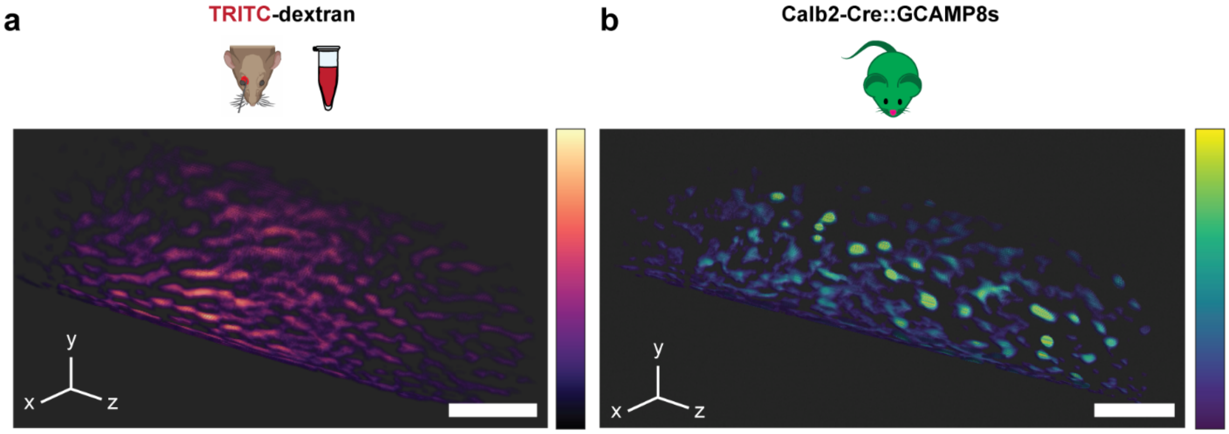


**Figure S14 a**, Example of volumetrically stitched TRIT-C data rendered in 3D. **b,** Example of volumetrically stitched Calb2:GCaMP8s data rendered in 3D. Scale bars, 500 µm.

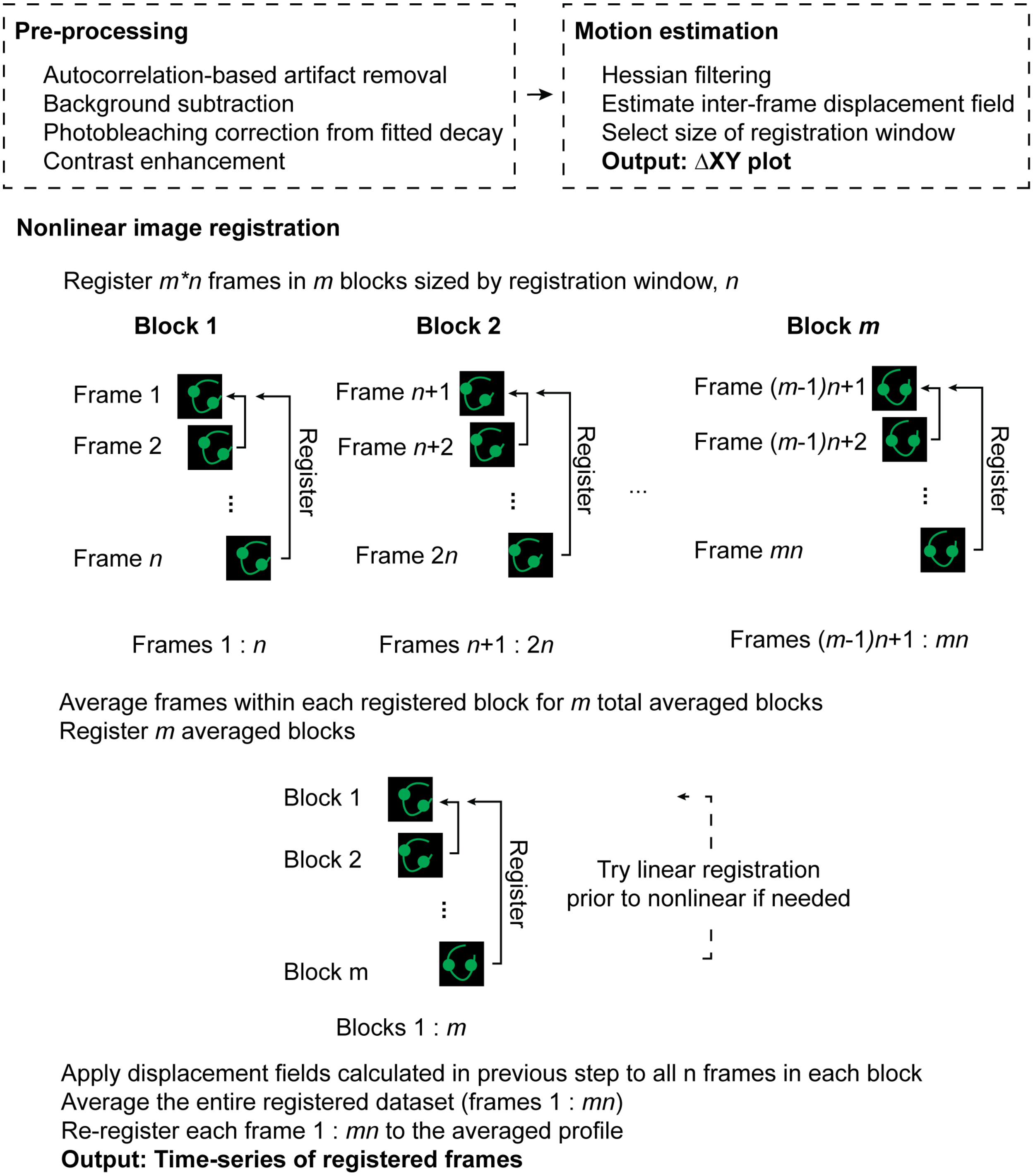


**Figure S15**. A diagram of nonlinear registration procedure for motion correction in functional imaging datasets.

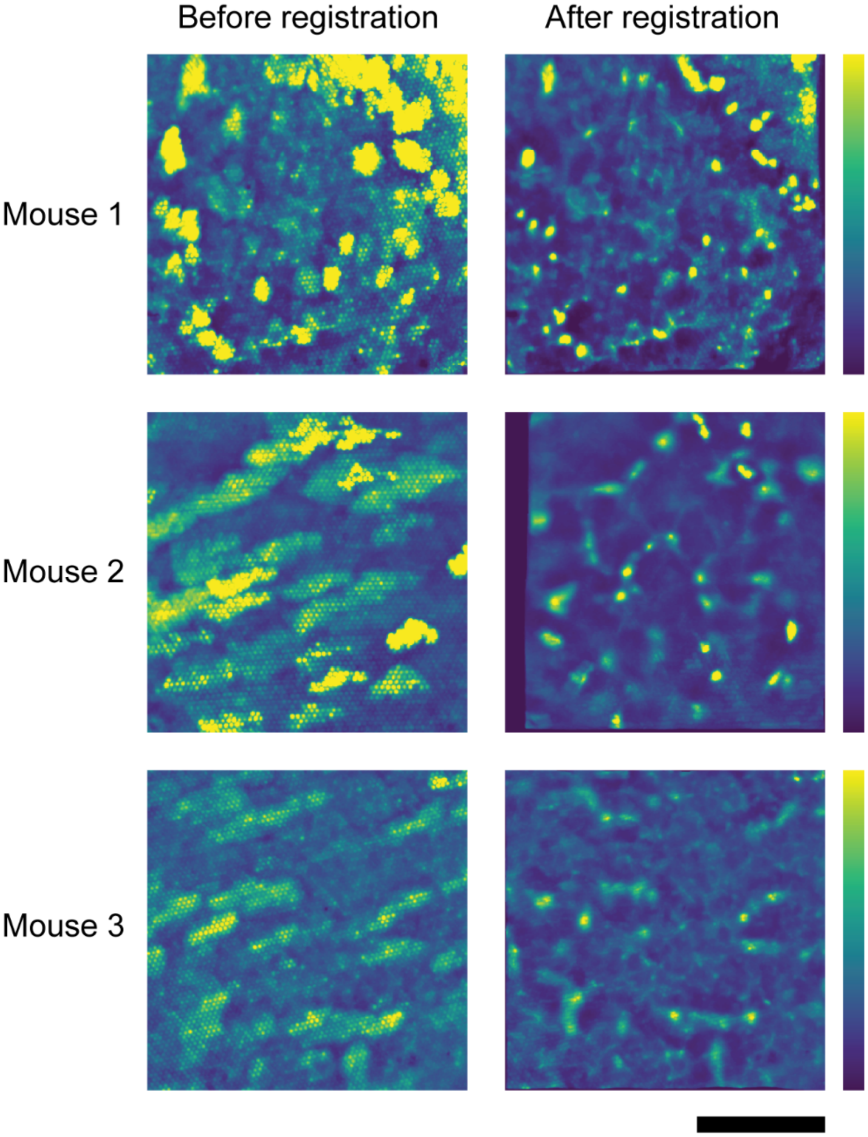


**Figure S16**. Maximum intensity projections over representative 2-min windows of Calb2:GCaMP8s fluorescence data acquired from 3 mice during carbachol delivery, prior to and following nonlinear image registration procedure. Fluorescence data scaled equivalently between all datasets. Scale bar, 500 µm.

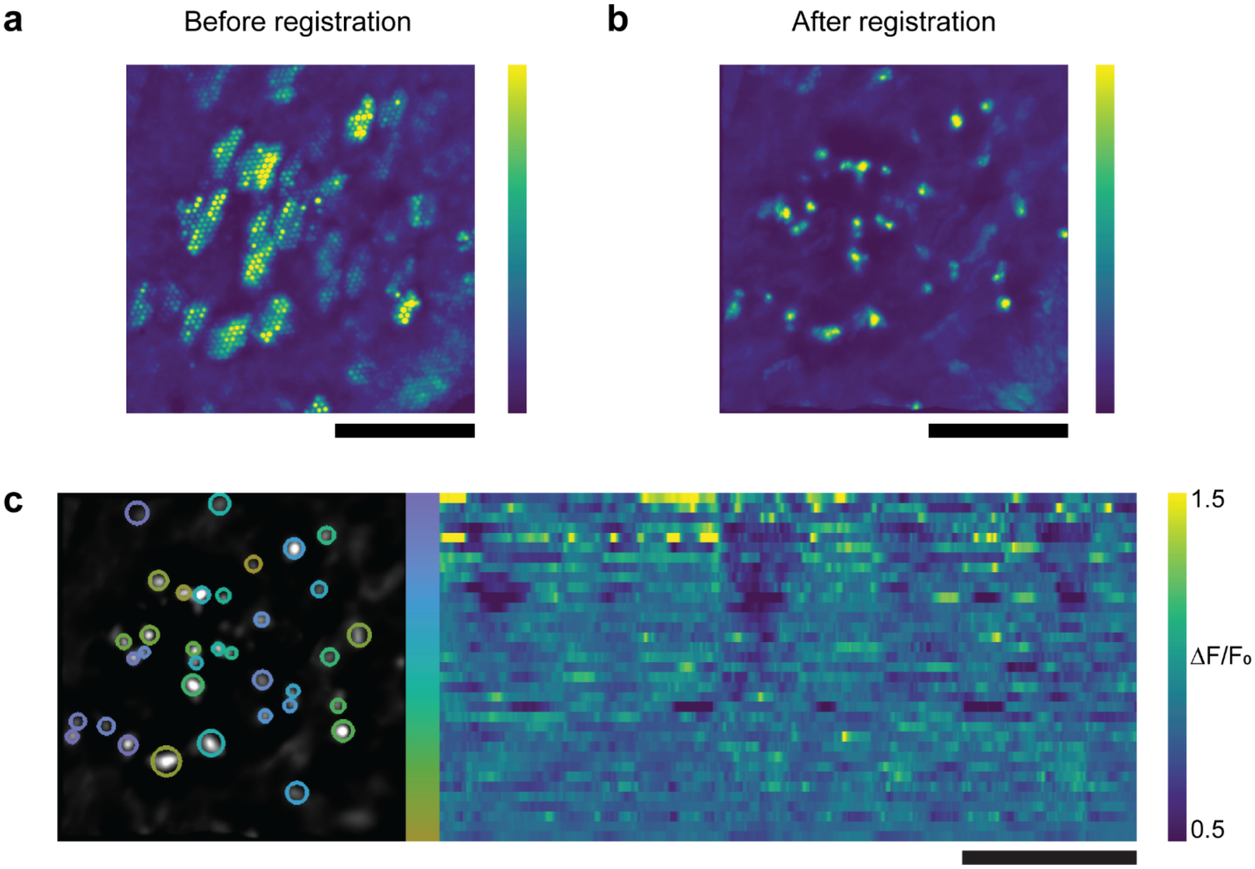


**Figure S17**. **a,** Maximum intensity projection of Calb2:GCaMP8s fluorescence images acquired over a 2-min baseline recording prior to nonlinear image registration. Scale bar, 500 µm. **b,** Maximum intensity projection of the same dataset following nonlinear image registration. Scale bar, 500 µm. Fluorescence contrast in a, b, scaled equivalently. **c,** Putative neuronal regions of interest (ROIs) selected from the dataset for GCaMP activity assessment, with colors of encircled ROIs corresponding to rows of the heatmap to the right. Scale bar, 30 s.

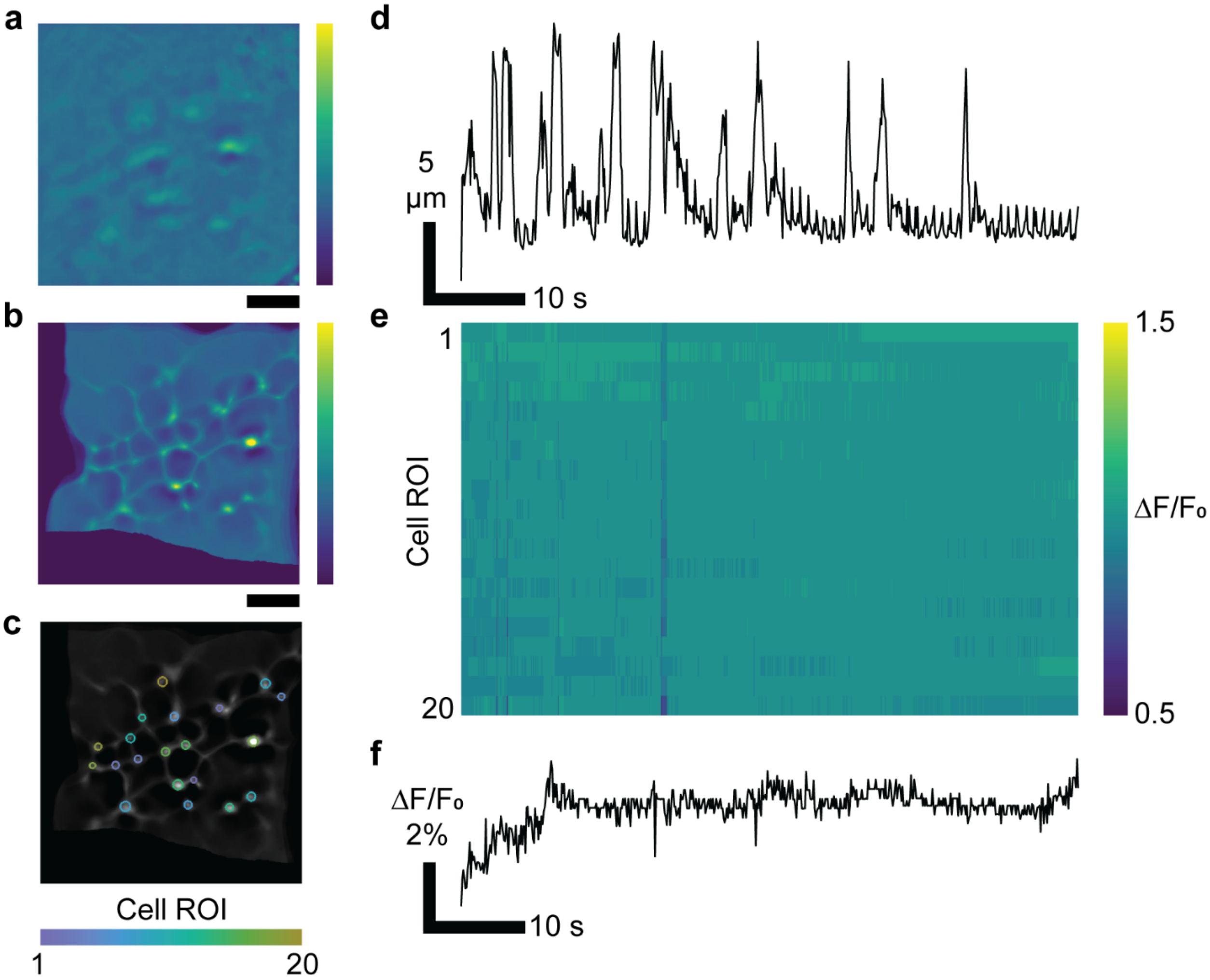


**Figure S18**. **a,** Maximum intensity projection of hSyn:mCherry expressing colon neurons over a 60-second in vivo recording window. Scale bar, 100 µm. **b,** Maximum intensity projection of the same dataset following nonlinear image registration. Fluorescence data in a, b scaled equivalently. **c,** Mask of 20 putative neuronal ROIs used to generate heat map data, with color of outline corresponding to row in heat map. **d,** Motility trace of the dataset over the 1-minute recording window. **e,** Heat map of changes in neuronal ROI fluorescence over recording window. **f,** Average response of data included in heat map over recording window.

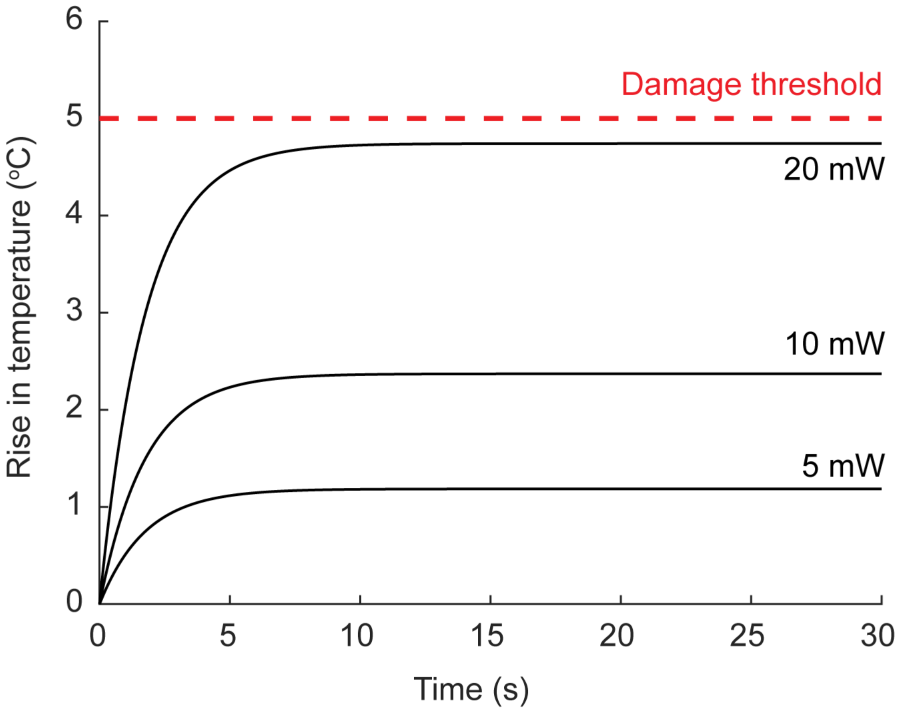



**Figure S19**. A simulation of optical heating in colonic epithelial tissue reports a minimal rise in temperature at 5 mW of continuous optical power delivery.

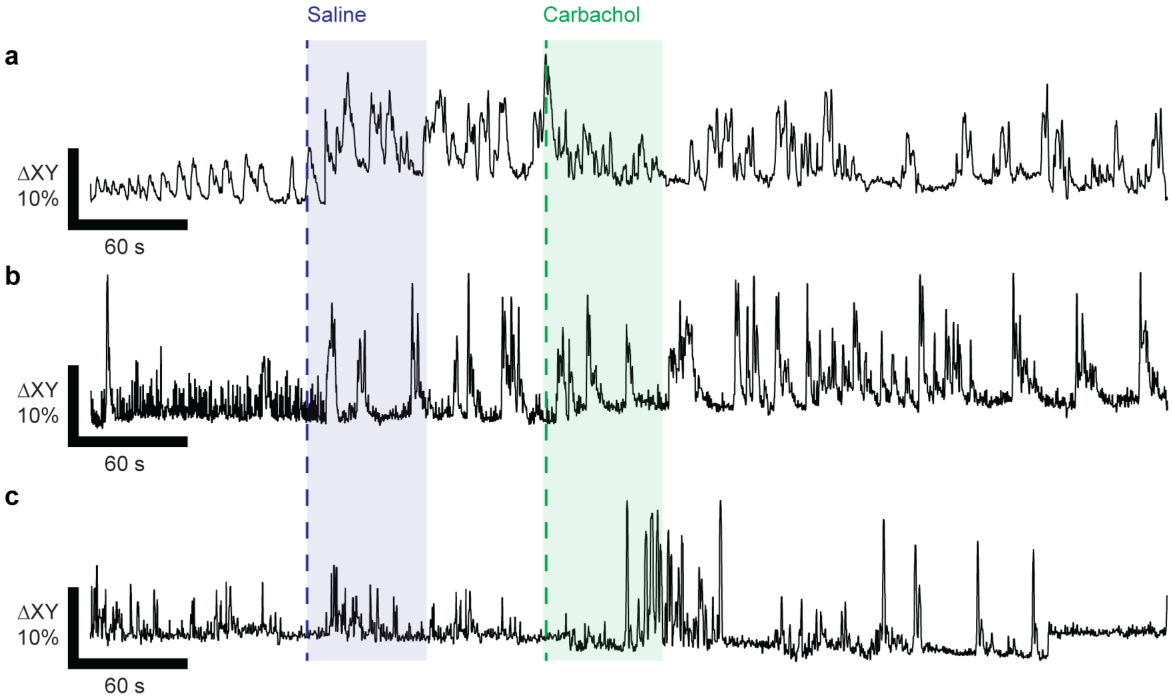


**Figure S20**. **a-c,** Examples of motility traces from each of n = 3 mice in the functional imaging dataset during stimulation by saline and carbachol infusion.

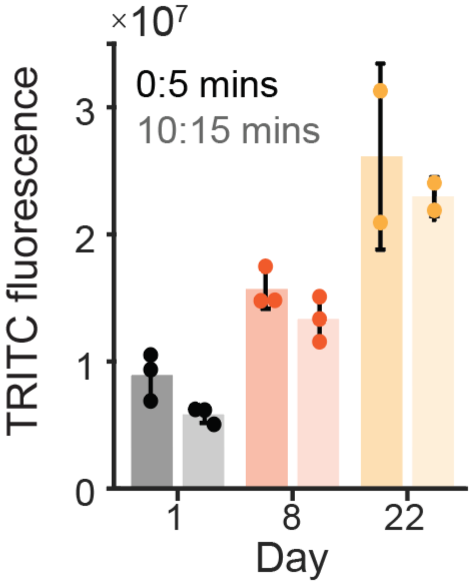


**Figure S21**. Average TRITC fluorescence before (day 1), during (day 8) and after recovery from (day 22) colitis at two different time periods after TRITC injection (left: 0-5 minutes; right: 10-15 minutes) (n = 3). Bars, mean, error bars, s.d.

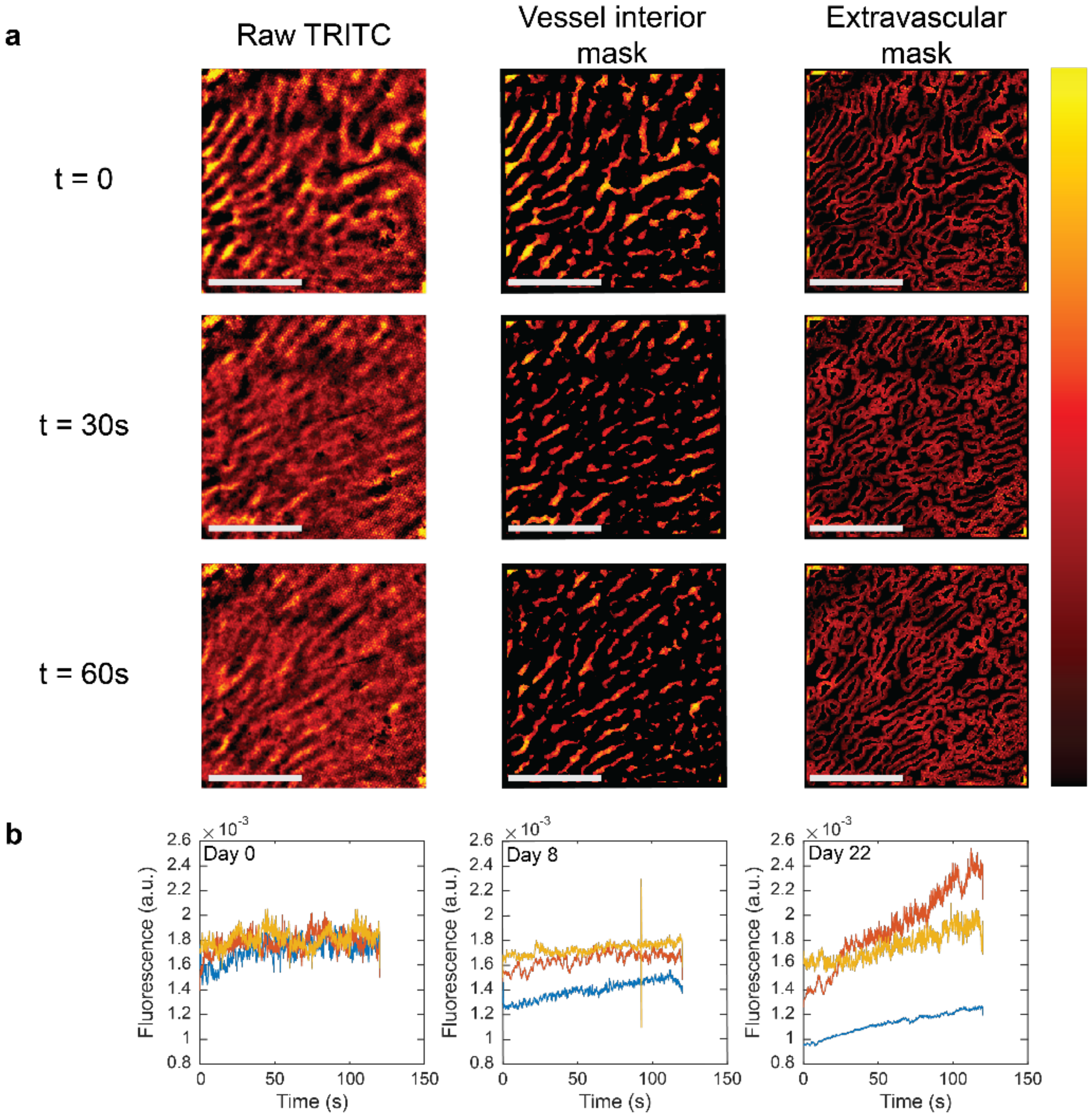


**Figure S22. a**, Representative Day 22 images of raw TRITC signal and subsequent vessel interior mask and extravascular mask at t = 0 seconds, 30 seconds, and 60 seconds after TRITC injection. Scale bar, 500 µm. b, Change in fluorescence in extravascular mask on day 0 (left), day 8 (center), and day 22 (right) of DSS study for n = 3 mice.

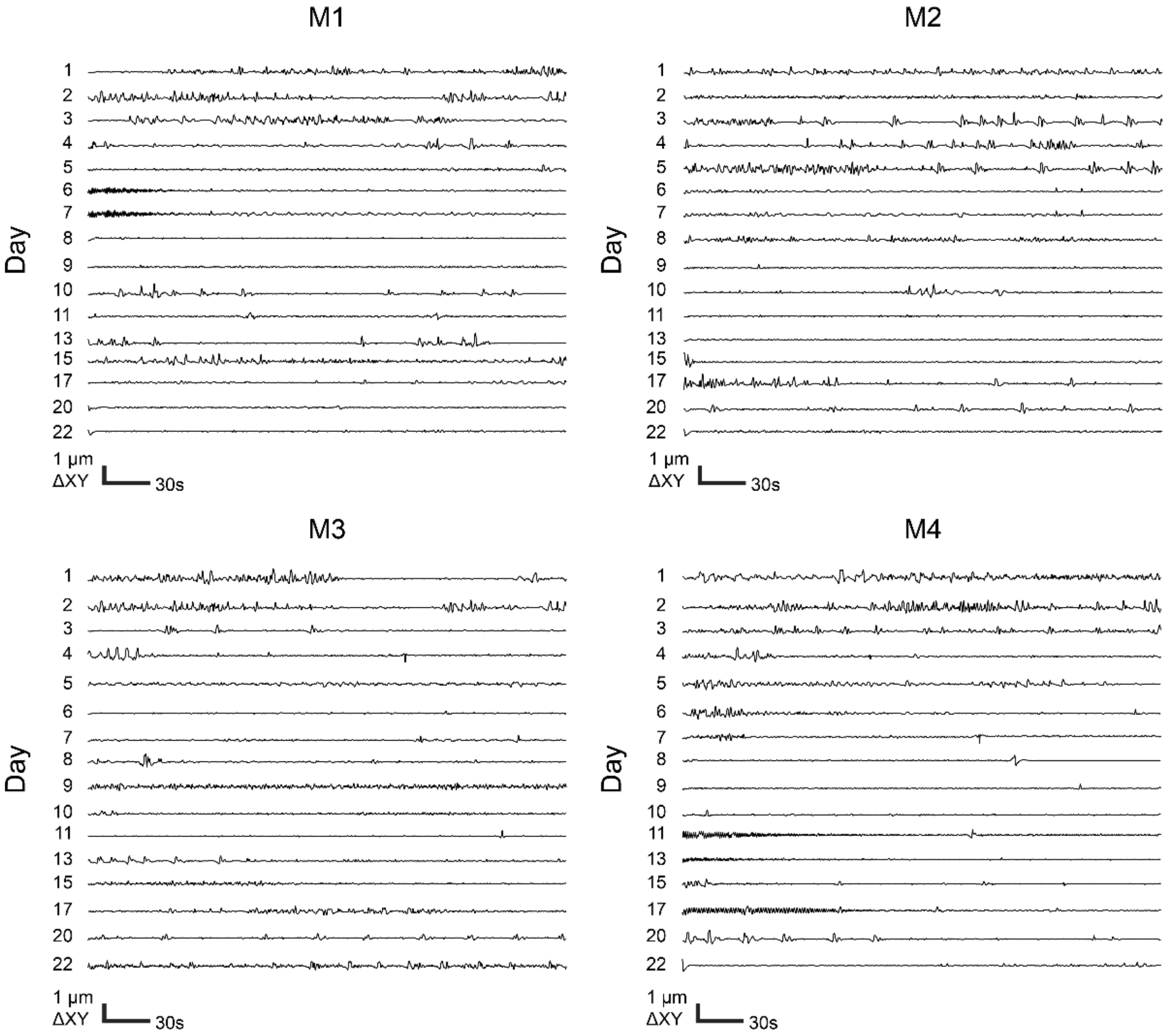


**Figure S23.** Motility traces frames from each mouse (n = 4) for each day in the DSS colitis study.

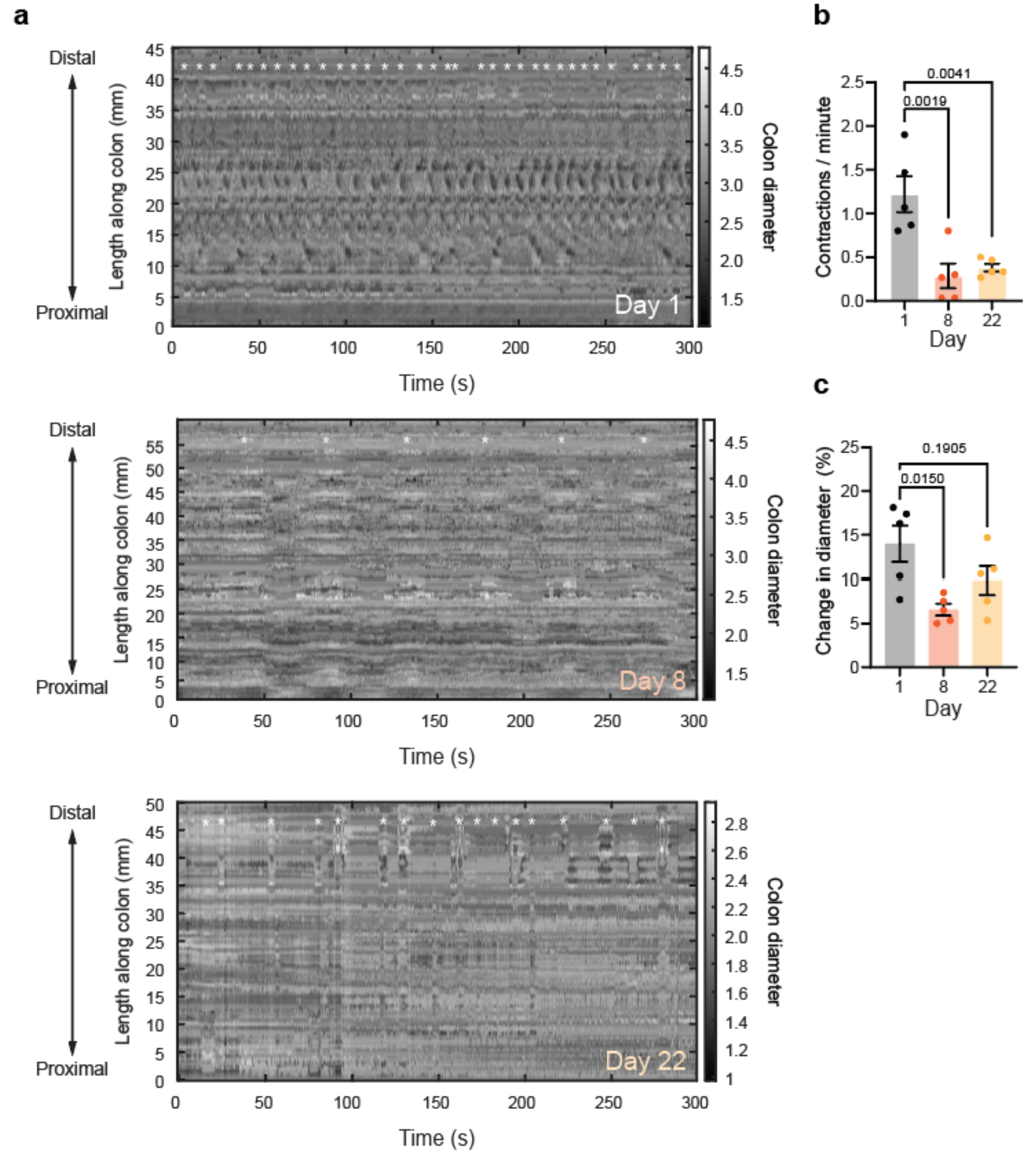



**Figure S24. a,** Example spatiotemporal maps from day 1, day 8, and day 22 of DSS treatment. Maps track colonic motility in *ex vivo* organ bath across time (x-axis) and at different locations (y-axis). Colon diameter is represented by the grayscale value. Contractions appear as vertical stripes in the map. **b-c,** Quantification of spatiotemporal maps, n = 5. **b,** Contraction frequency One-way ANOVA ($F = 12.39$, $P = 0.0012$) with follow-up Tukey’s multiple comparisons test. **c,** Change in diameter during contraction. One-way ANOVA ($F = 5.611$, $P = 0.0190$). Bars, mean; error bars, s.e.m.

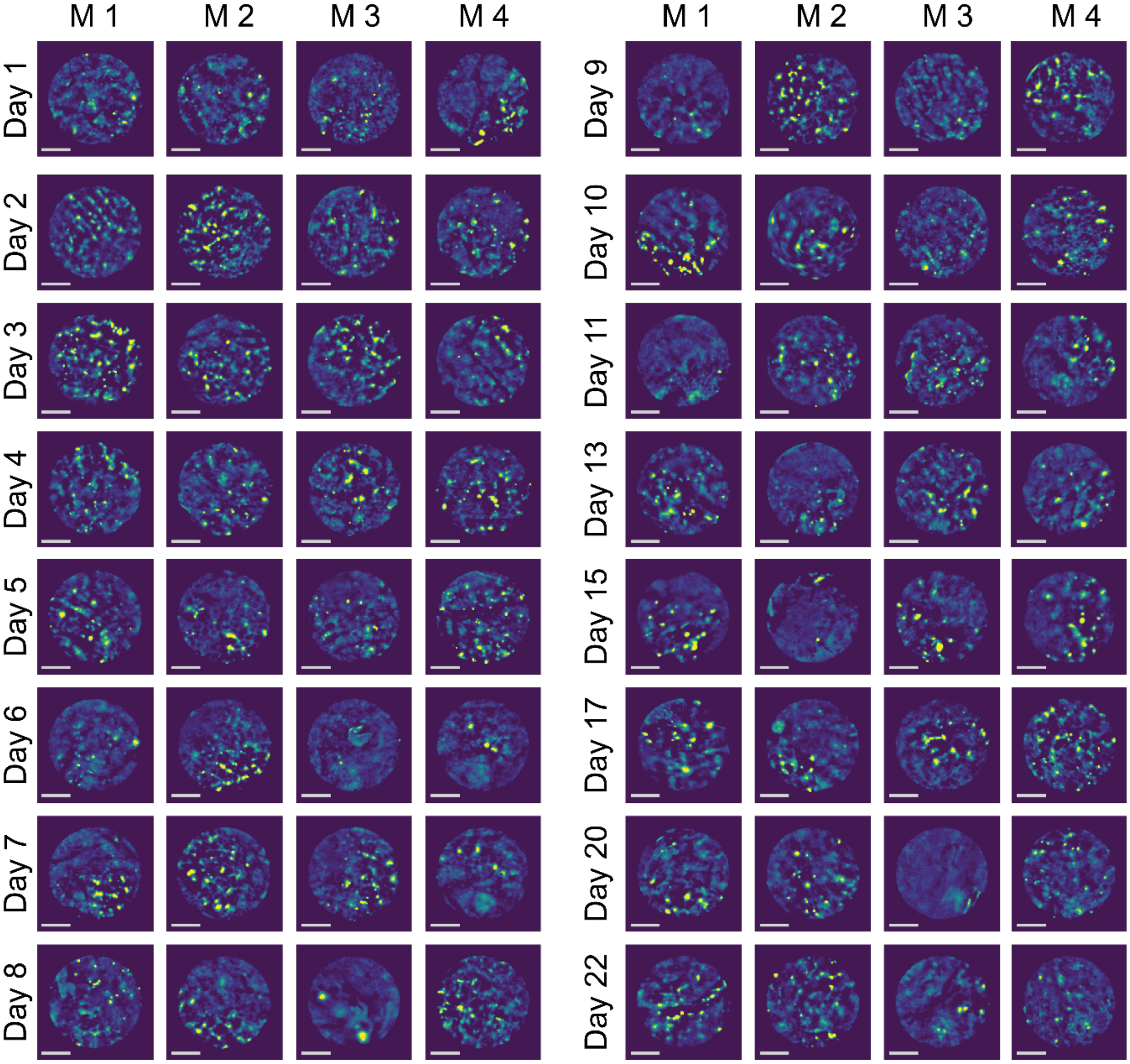


**Figure S25.** Representative GCaMP8s frames from each mouse (n = 4) for each day in the DSS colitis study. Scale bar, 500 μm. Fluorescence scaled equivalently.

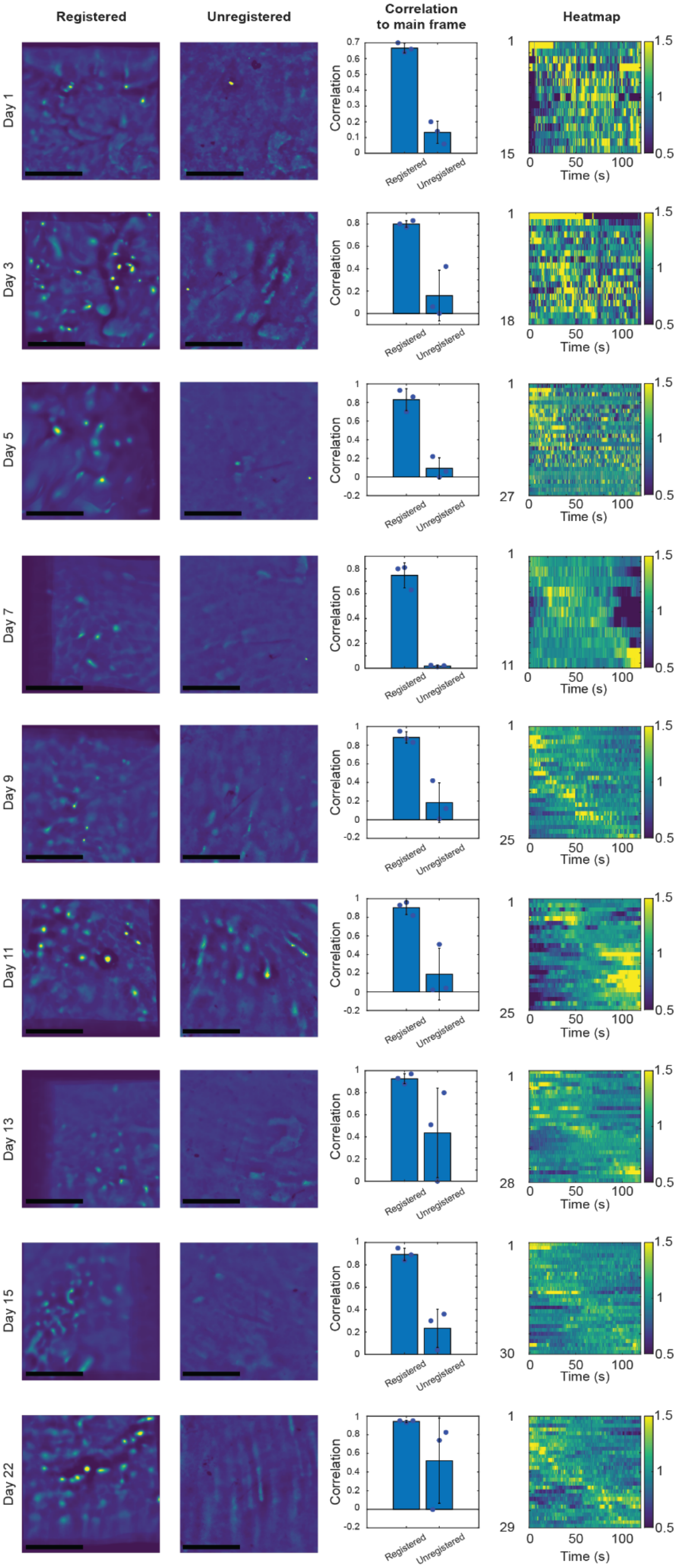

Registered
Unregistered
Correlation to main frame
Heatmap
Day 1
Correlation
0.7 0.6 0.5 0.4 0.3 0.2 0.1 0
Registered Unregistered
1 15
0 50 100
Time (s)
1.5 1 0.5
Day 3
Correlation
0.8 0.6 0.4 0.2 0
Registered Unregistered
1 18
0 50 100
Time (s)
1.5 1 0.5
Day 5
Correlation
1 0.8 0.6 0.4 0.2 0 -0.2
Registered Unregistered
1 27
0 50 100
Time (s)
1.5 1 0.5
Day 7
Correlation
0.8 0.6 0.4 0.2 0
Registered Unregistered
1 11
0 50 100
Time (s)
1.5 1 0.5
Day 9
Correlation
1 0.8 0.6 0.4 0.2 0 -0.2
Registered Unregistered
1 25
0 50 100
Time (s)
1.5 1 0.5
Day 11
Correlation
1 0.8 0.6 0.4 0.2 0 -0.2
Registered Unregistered
1 25
0 50 100
Time (s)
1.5 1 0.5
Day 13
Correlation
1 0.8 0.6 0.4 0.2 0
Registered Unregistered
1 28
0 50 100
Time (s)
1.5 1 0.5
Day 15
Correlation
1 0.8 0.6 0.4 0.2 0
Registered Unregistered
1 30
0 50 100
Time (s)
1.5 1 0.5
Day 22
Correlation
1 0.8 0.6 0.4 0.2 0 -0.2
Registered Unregistered
1 29
0 50 100
Time (s)
1.5 1 0.5

**Fig S26**. Representative registered (first column) and unregistered (second column) mean intensity projections of GCaMP8s fluorescence over 2-minute recording windows over the course of the DSS colitis study. Registration consistently improved inter-frame correlation scores (n = 3 mice) to permit reliable time series data analysis and heat map construction. Scale bar, 500 µm. All fluorescent image intensity data scaled equivalently.

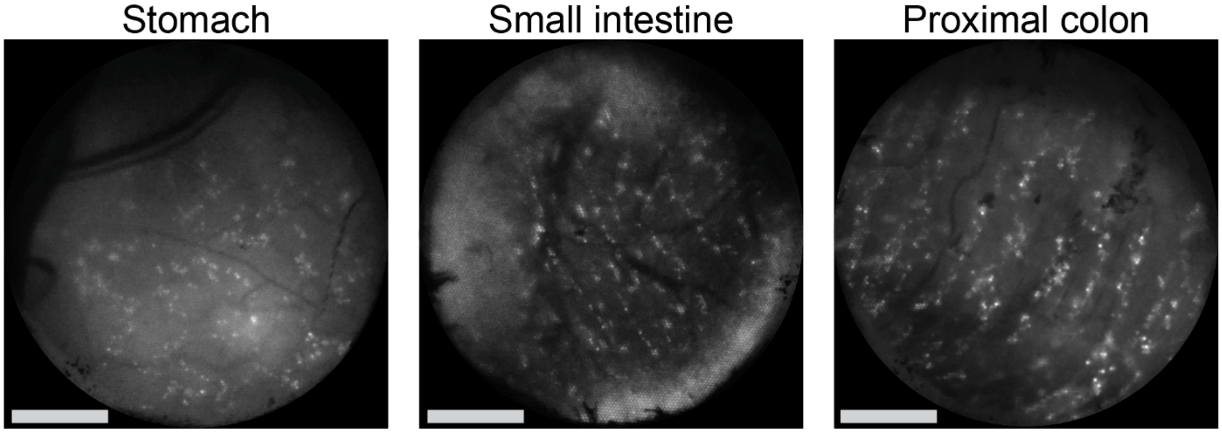


**Figure S27.** Fiberscope imaging in stomach, small intestine, and colon of Calb2::GCaMP8s mice. Scale bar, 500 µm.

### Supporting Videos

**Supporting Video 1.** Unprocessed video of GCaMP8s fluorescence dynamics (real time) in the colon of a Calb2-GCaMP8s mouse collected using a Fiberscope at a rate of 10 fps.

**Supporting Video 2.** GCaMP8s fluorescence dynamics in the colon of a Calb2-GCaMP8s mouse, processed for background subtraction (left) and undergoing displacement calculation (right). Video collected at 10 fps.

**Supporting Video 3.** GCaMP8s fluorescence changes in the colon of a Calb2-GCaMP8s mouse before correction for motion artifacts (left) and after correction for motion artifacts (right). Video collected at 10 fps.

**Supporting Video 4.** Tetramethylrhodamine isothiocyanate (TRITC) dextran (MW = 4 kDa) fluorescence in the colonic vasculature of a Calb2-GCaMP8s mouse immediately after retro-orbital injection of TRTIC (100 µL, 2 mg/mL). Video collected prior to the initiation of DSS (day 1 of study). Video collected at 10 fps and processed for background subtraction.

**Supporting Video 5.** TRITC fluorescence in the colonic vasculature of a Calb2-GCaMP8s mouse immediately after retro-orbital injection. Video collected on day 8 of the DSS study (active colitis). Video collected at 10 fps and processed for background subtraction.

**Supporting Video 6.** TRITC fluorescence in the colonic vasculature of a Calb2-GCaMP8s mouse immediately after retro-orbital injection. Video collected on day 22 of the DSS study (following 2-week recovery). Video collected at 10 fps and processed for background subtraction.

**Supporting Video 7.** GCaMP8s dynamics in the colon of a Calb2-GCaMP8s mouse, on day 1 of DSS study (baseline). Video collected at 10 fps and processed for background subtraction.

**Supporting Video 8.** GCaMP8s fluorescence dynamics in the colon of a Calb2-GCaMP8s mouse on day 8 of DSS study (active colitis). Video collected at 10 fps and processed for background subtraction.

**Supporting Video 9.** GCaMP8s fluorescence changes in the colon of a Calb2-GCaMP8s mouse on day 22 of DSS study (post 2 weeks recovery). Video collected at 10 fps and processed for background subtraction.
